# Human-based and nuclease-free programmable RNA knockdown with reduced transcriptome-wide toxicity

**DOI:** 10.64898/2026.12.02.770920

**Authors:** Riley W. Sinnott, Bryan C. Dickinson

**Affiliations:** Department of Chemistry, University of Chicago, 5735 S. Ellis Ave., Chicago, IL 60637, USA; Department of Pathology, University of Chicago, 5735 S. Ellis Ave., Chicago, IL 60637; Biohub, Chicago, IL 60642, USA

## Abstract

Programmable RNA degradation enables both biological research and emerging RNA-directed therapeutics, but existing genetically encodable platforms rely on applying nucleases that drive significant off-target transcript degradation resulting in cellular toxicity and immunogenicity. Here we report CIRTSv2-ZFP36^F126N^, a 459-amino-acid programmable RNA-degradation system built entirely from human proteins. We screened human proteins for proximity-dependent, but RNA-binding independent knockdown of disease-relevant transcripts and paired the most active effector, ZFP36, with CIRTS, a humanized, guide-dependent RNA-targeting module. Rather than cleaving RNA directly, CIRTSv2-ZFP36^F126N^ recruits endogenous decay and translational silencing machinery, reducing the number of significantly perturbed off-target transcripts by ∼80% relative to Cas13d and shRNA. The platform achieves efficient knockdown of multiple disease-relevant mRNAs and lncRNA, lowers toxic α-synuclein protein by over 50%, and improves cell viability in an α-synuclein-overexpression model. Its compact, all-human design expands the mechanistic space available for RNA-targeting therapeutics and provides an improved platform for programmable RNA control.

## Main

Harnessing biological processes based on induced proximity has emerged as an important driver for therapeutic innovation^1^. Rather than rely on one-dimensional effects driven solely by target binding, a bifunctional agent instead recruits endogenous machinery and expands the functional repertoire of possible outcomes. Targeted protein degraders exemplify this logic, redirecting native E3 ligases to eliminate proteins that resist conventional inhibition, and the same strategy has now been extended to phosphatases, kinases, and other regulatory enzymes^2^. RNA degradation is governed by an equally rich set of endogenous regulators, including deadenylases, decapping complexes, ribonucleases, and the RNA-binding proteins (RBPs) that recruit them, which collectively orchestrate transcript stability and translation^3^. While the diversity of RBP-mediated regulation has been rapidly uncovered, this machinery has remained largely untapped as a programmable therapeutic resource^4,5^.

Programmable RNA knockdown technologies have thus far generally been built around guide-dependent oligos that recruit enzymes that directly cut a target RNA. For example, RNA interference and RNA-targeting CRISPR effectors such as Cas13 have enabled both biological interrogation and therapeutic reduction of disease-driving transcripts, but each confronts interconnected limits of specificity and delivery^6,7^. Potent small interfering RNA (siRNA) knockdown requires extensive chemical modification, restricting use to targets reachable by lipid nanoparticle or ligand conjugation delivery modalities that constrain both discovery-scale throughput and therapeutic reach^8,9^. Short hairpin RNAs (shRNA) are genetically encodable and thus amenable to more versatile viral delivery vehicles, but produce substantial off-target perturbation and cellular toxicity^10,11^. Cas13d is likewise genetically encodable, but degrades RNA indiscriminately unless the effector-to-target ratio is held within a narrow window, a condition complicating therapeutic viral delivery, where neither per-cell genome copy number nor target transcript abundance can be predicted^12–15^. Cas13d’s bacterial origin further compounds the problem, placing the sustained expression needed for durable silencing in tension with immunogenicity risks^16^.

Here we set out to build a genetically encodable, programmable RNA-degradation technology that exploits endogenous decay machinery to overcome broad toxicity limitations derived from direct nuclease activity. We started with CIRTS, our CRISPR/Cas-inspired RNA-targeting system, a compact gRNA-dependent platform assembled entirely from human protein domains^17^. Because CIRTS has no intrinsic catalytic activity, the regulatory outcome for the target RNA is determined by the fused effector. This makes CIRTS an ideal platform to test if effectors that recruit human regulators via an induced proximity mechanism can effectively substitute for nuclease-driven cleavage and potentially improve toxicity. In this work, we screened human RBPs as CIRTS-effector fusions to identify potent, specific transcript destabilizers, and identified a CIRTS–ZFP36 fusion that drives robust knockdown when directed to either the coding sequence (CDS) or 3′ untranslated region (UTR) of disease-relevant mRNAs. Successive gRNA and protein engineering yielded CIRTSv2–ZFP36^F126N^, which combines a circularized gRNA with a 459-amino-acid effector and matches Cas13d and shRNA knockdown efficiency while substantially improving broad transcriptomic perturbation profiles. In an α-synuclein-overexpressing SH-SY5Y cell line model of Parkinson’s disease, AAV-delivered CIRTSv2–ZFP36^F126N^ targeting *SNCA* mRNA improved cell survival. Together, this work establishes recruitment of native RNA regulators as a viable route to programmable transcript control and delivers a compact, all-human platform for therapeutic RNA dosage regulation.

### Cas13d or shRNA cellular expression alone induces wide-spread transcriptome perturbation

Typical specificity comparisons between RNA-degradation modalities focus on transcriptome-wide comparisons between deployment with non-targeting (NT) and on-target (OT) gRNA sequences, without controls that account for variation from delivery method or exogenous protein and RNA expression^18–21^. While the NT vs. OT comparison is a relevant metric for evaluating specific OT gRNA performance or, in the case of Cas13d, target-dependent triggering of collateral off-target RNA cleavage, these comparisons have limited relevance to in-cell evaluation of RNA-degraders in therapeutic contexts, because the effector is expressed in both the NT and OT conditions. We hypothesized that a more therapeutically relevant comparison would instead be with a cell balanced for experimental effects but not receiving the effector in question, rather than a cell treated with the effector and NT gRNA.

Therefore, we first tested for effector-dependent effects driven by two common, genetically encodable RNA-degradation modalities, Cas13d and shRNA, in cells with a NT gRNA sequence. We designed a plasmid expressing the CRISPR-Cas13d system derived from *Ruminococcus flavefaciens* XPD3002 (RfxCas13d, but referred to here as Cas13d), alongside a previously published NT gRNA orthogonal to the human transcriptome (targeting a lambda phage sequence), as well as a similar plasmid where the Cas13d open reading frame (ORF) is replaced with the green fluorescent protein (GFP) ORF (**Fig. 1a**). We then cloned a third plasmid where the gRNA was replaced with a shRNA sequence designed to contain a spacer sequence similar to the Cas13d NT gRNA, albeit shortened from the 23 nucleotide (nt) sequence common to Cas13d gRNA design to 19 nts typically used for effective shRNA targeting. To assess broad transcriptome perturbations associated with expressing either Cas13d or shRNA within a cell we transiently transfected human embryonic kidney (HEK) 293T cells with each of the three plasmids encoding either Cas13d and gRNA, GFP and gRNA, or GFP and shRNA (**Fig. 1b**), and 48 hours later, performed next-generation sequencing (NGS) on RNA isolated from each cell population.

**Fig. 1:**
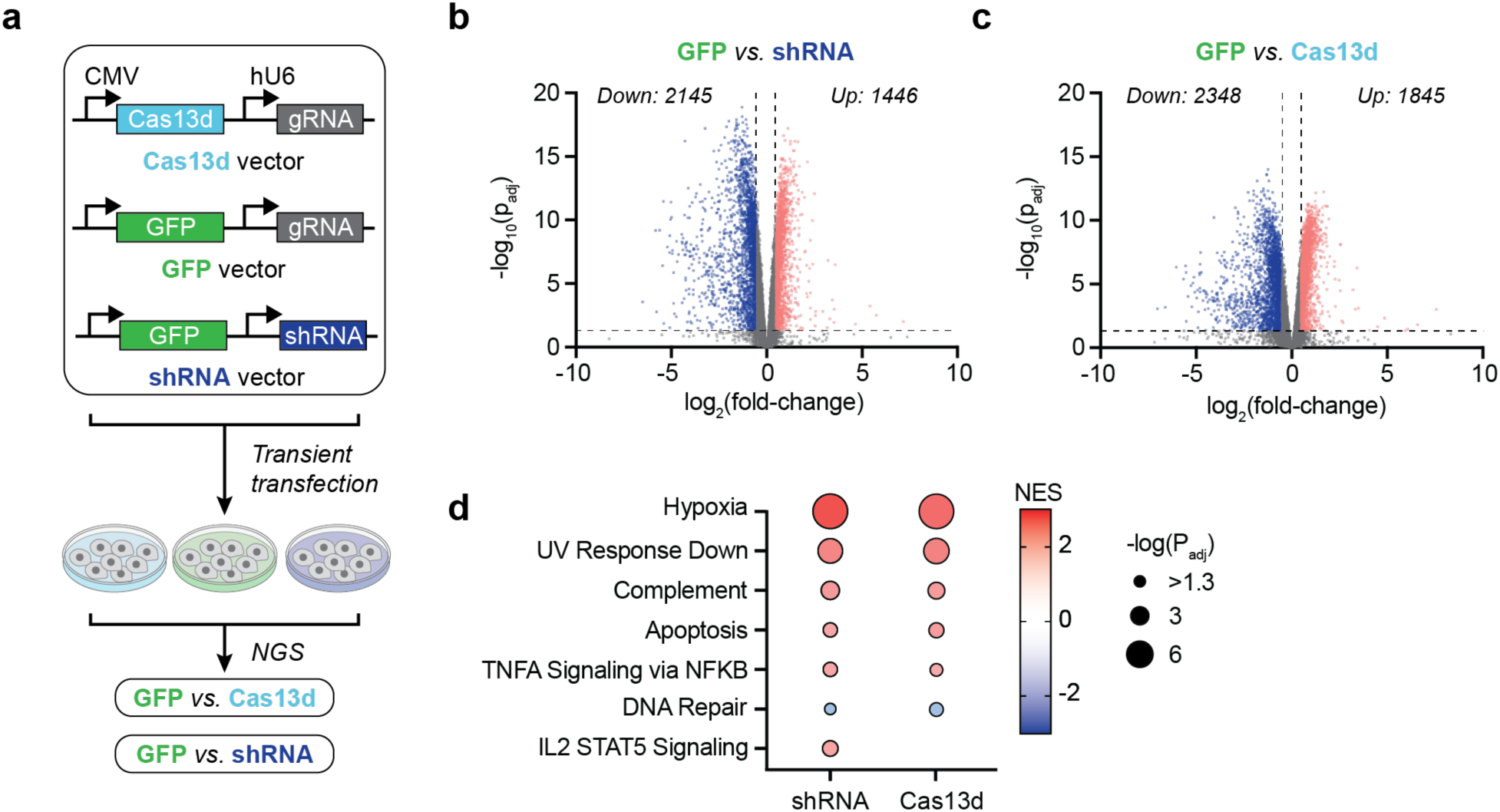
Transcriptome-wide perturbations of Cas13d and shRNA technologies. **a**, Vector maps for Cas13d protein + NT gRNA, GFP protein + NT gRNA, and GFP protein + NT shRNA expression constructs, as well as general workflow from transient transfection through next-generation sequencing (NGS) of the transcriptome from each condition. **b-c**, Volcano plot analyses, showing relative enrichment and deenrichment of transcripts in indicated conditions. In the GFP/gRNA-NT versus GFP/shRNA-NT comparison (**b**), 13,683 total transcripts were detected in both conditions, with 1446 transcripts significantly enriched and 2145 transcripts significantly deenriched. In the GFP/gRNA-NT versus Cas13d/gRNA-NT comparison (**c**), 1845 transcripts were significantly enriched and 2348 transcripts significantly deenriched. **d**, Hallmark MSigDB Gene Set Enrichment Analysis of transcripts meeting significance and fold-change cutoffs for each RNA-seq comparison (**b** and **c**). Pathways related to general stress and immune responses are shown here, with a full list of significant pathways reported in **Supplementary Fig. 1**. Both normalized enrichment score (NES) and adjusted p-value are reported. All experiments were carried out in HEK293T cells (n = 3 biological replicates for each condition). Cutoffs for significance in the volcano plots: p_adj_ < 0.05, fold-change > 42%.

We observed many transcript level changes when comparing the shRNA condition to the GFP control: 1446 transcripts were found to be significantly increased, while 2145 transcripts were decreased (cutoffs: p_adj_ < 0.05, fold-change > 42%) (**Fig. 1b**). While these results are perhaps not wholly unsurprising given the reported shRNA-mediated cytotoxicity (ostensibly due to competition with endogenous microRNA for processing and downstream Argonaute protein binding), these findings set an important, quantifiable benchmark of a known shRNA shortcoming^22^. Interestingly, when the same fold-change and significance cutoffs were applied to NGS data from the Cas13d-transfected cells, we measured even greater broad transcriptome perturbation. Cas13d expression alone, even without an OT gRNA that may trigger collateral cleavage, resulted in 1845 transcripts with increased expression and 2348 transcripts with decreased expression, as compared with the GFP-transfection control (**Fig. 1c**). Furthermore, because both the GFP and Cas13d plasmids express the same gRNA sequence, these off-target effects likely result primarily from the Cas13d effector itself, potentially through its reported gRNA-independent RNA-binding capabilities and intrinsic nuclease activity^23^.

In additional support of this point, we subjected the perturbed transcripts in each comparison to gene set enrichment analysis (GSEA) to gain insight on what pathways may be altered by shRNA and Cas13d expression^24^ (all significant gene sets can be found in **Supplementary Fig. 1**). After grouping gene sets related to cellular stress and immune response, we found that both shRNA and Cas13d expression elicited similar gene set enrichment and deenrichment, with some additional enrichment in IL2 and STAT5 signaling and hypoxia response gene sets for the shRNA condition (**Fig. 1d**). While these results likely overestimate the off-target effects achievable by Cas13d due to the efficiency of transient transfection, they still underscore how Cas13d has similar dosing issues to shRNA which can be difficult to control, especially in therapeutic settings. These results demonstrate the need for genetically encodable RNA-degradation platforms characterized by flexible dosing windows.

### Identification and evaluation of novel CIRTS-degraders targeting the PMP22 mRNA

We reasoned a central issue contributing to Cas13d’s broad transcriptomic perturbation and dosing issues is the protein’s intrinsic nuclease activity which creates a trade-off between on-target activity and the potential for nonspecific RNA degradation. In support of this hypothesis, Cas13 variants engineered for higher transcriptome-wide fidelity fail to efficiently degrade their target compared to wild-type Cas13d^15^. For comparison, we define effectors with intrinsic nuclease activity subject to this limitation such as Cas13 or our previously described CIRTS fusion with the Pin nuclease domain from SMG6 (CIRTS-Pin) as “direct” effectors (**Fig. 2a**).

**Fig. 2:**
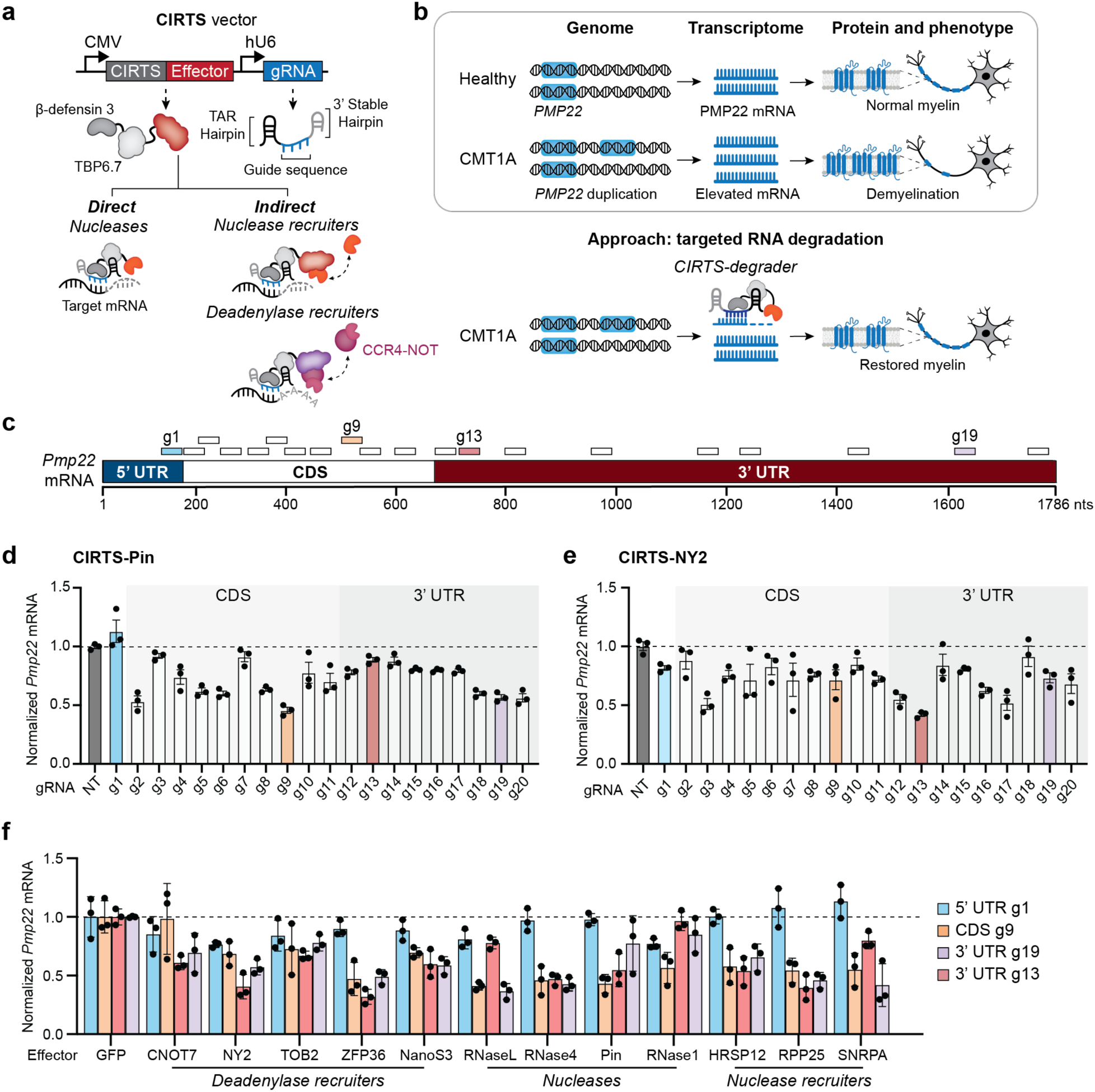
Evaluation of novel CIRTS-degraders targeting PMP22 mRNA. **a**, Vector used in this study for CMV-driven CIRTS-effector protein fusion and hU6-driven CIRTS gRNA expression (top). Schematic depicts the mechanisms of action for “direct” effectors, such as nucleases, as well as “indirect” effectors which rely on interactions with intracellular nuclease or deadenylase moieties to affect proximal RNA. **b,** Graphical representation of normal *PMP22* copy number (Healthy) versus *PMP22* genetic duplication (CMT1a), and resultant effects on myelin health (top, boxed). Treatment with an RNA-degrader can rescue this phenotype by reducing *PMP22* mRNA abundance and therefore PMP22 protein to wildtype levels resulting in improved myelin health (bottom). **c**, Map of the *Pmp22* mRNA detailing the 5’ UTR, CDS, and 3’ UTR. gRNA landing sites are indicated relative to the distance in nucleotides (nts) from the 5’ cap. **d-e**, CIRTS-Pin (**d**) or CIRTS-NY2 (**e**) with the indicated gRNAs. Data are normalized to the CIRTS-matched NT gRNA condition (grey bars). **f**, Quantification of *Pmp22* mRNA levels, as measured by qPCR after transfection with the CIRTS-degrader panel and either 5’ UTR g1, CDS g9, 3’ UTR g13, or 3’ UTR g19. Data for each condition is normalized to the gRNA-matched CIRTS-GFP control. All experiments were performed in NIH/3T3 cells (n = 3 biological replicates). Bar graph values are shown as mean ± SEM with data points. Statistical analyses: one-way ANOVA with *post-hoc* Dunnett’s multiple comparisons test (See **Source Data** for calculations).

To identify RNA-degraders which overcome the specificity risks inherent in direct effector technologies, we focused on further identifying and developing what we define as “indirect” effectors, which recruit additional endogenous RNA-degradation machinery through protein-protein interactions to destabilize proximal mRNA (i.e. induced proximity) rather than directly degrade it through immediate nuclease activity (**Fig. 2a**). Theoretically, the functional capacity of indirect effectors is tied to both the dosing of the indirect effector as well as the dosing of the effector’s endogenous binding partners, potentially limiting the amount of off-target degradation to physiologically relevant levels rather than higher potentials afforded by direct catalysis. Additionally, for effectors that recruit RNA-degradation machinery through induced proximity, efficacy should be separate from RNA-binding capacity, enabling inactivation or removal of RNA-binding capability to increase specificity without compromising efficacy.

Our group has previously shown that the N-terminal of YTHDF2 (NY2), a cytoplasmic m^6^A reader protein, is an efficient RNA-destabilizer when fused to both dCas13b and CIRTS with nuclear export signals (NES)^17,25^. YTHDF2 recruits the cell’s native CCR4-NOT complex, which catalyzes the shortening of mRNA’s polyA tails in a process known as deadenylation, resulting in transcript destabilization and translational repression^26,27^. To develop highly specific and effective CIRTS-degraders, we set out to design and generate a panel of CIRTS-degrader designs, testing the relative efficacy of a variety of effector domains, including nucleases (i.e., direct effectors), as well as effectors that recruit intracellular nucleases or deadenylases natively involved in RNA stability control (i.e., indirect effectors).

To this end we selected 12 human RBPs with reported RNA-destabilizing properties from the literature (2 previously reported as CIRTS fusions and 10 novel to this study) that broadly fell into either of our direct or indirect effector classifications. Synthetic reporter transcripts are commonly used to evaluate RNA-targeting technologies^28^, but in our previous work with CIRTS translational activators, we observed a clear disconnect between effector data obtained using reporter constructs versus endogenous transcripts^29^. Therefore, here, we focused on screening around endogenous disease-associated mRNAs to evaluate the efficacy of our novel CIRTS-degraders to increase the biological relevance of our screening results. The first of these was *PMP22*, whose protein product, peripheral myelin protein-22, is an essential component of the myelin protecting neuronal axons in the peripheral nervous system^30^. *PMP22* is a therapeutically-relevant target for RNA-degraders: duplication of the *PMP22* gene and subsequent PMP22 protein overexpression results in Charcot-Marie-Tooth Type-1a (CMT1A), a common peripheral neuropathy with no current therapeutic options (**Fig. 2b**)^31^. There have been preclinical efforts to develop exogenously-delivered siRNA as well as AAV-delivered shRNA therapies targeting *PMP22* mRNA^32–34^. There is, therefore, a demonstrated clinical interest in new technologies to specifically control the level of this target transcript that would benefit from strategies with greater deliverability and/or safety.

To test novel CIRTS-degraders targeting *PMP22* mRNA, we first sought to identify gRNA sequences that facilitated CIRTS binding and mRNA degradation. We designed 20 gRNA sequences complementary to mouse *Pmp22* mRNA spanning the 5’ UTR, CDS, and 3’ UTR (**Fig. 2c**) (a full description detailing gRNA design can be found in **Methods**). We first tested these 20 gRNA in conjunction with our two previously published CIRTS-degrader modalities, CIRTS-Pin and CIRTS-NY2, to set representative benchmarks for gRNA landing preferences for nuclease- and deadenylase-recruiting effectors, respectively^17^. We transfected NIH/3T3 mouse embryonic fibroblasts, which natively express *Pmp22*, with plasmid encoding either CIRTS-Pin or CIRTS-NY2 paired with a *Pmp22*-targeting gRNA (g1-20) or NT gRNA control. RNA was isolated from the cells 48 hours later and *Pmp22* mRNA levels were measured by quantitative PCR (qPCR).

Among CIRTS-Pin-treated cells, we generally observed that gRNA landing in the CDS led to the highest levels of *Pmp22* mRNA knockdown, with g9 eliciting the greatest reduction in PMP22 mRNA levels (54%; **Fig. 2d**). Within the 3’ UTR, CIRTS-Pin mediated less consistent knockdown, with some limited success with gRNA proximal to polyA tail (g19). Interestingly, the same gRNA panel paired with CIRTS-NY2 showed a different trend, with top-performing gRNAs falling in the 3’ UTR, especially g13, which landed just downstream of the *Pmp22* mRNA stop codon and reduced *Pmp22* mRNA levels 58% (**Fig. 2e**). These results demonstrate that different effector mechanisms impact gRNA landing preferences for different CIRTS-degraders in ways that are consistent with what is known about each effector.

CIRTS-NY2’s optimal performance in the 3’ UTR and specifically near the stop codon agrees with studies that map native YTHDF2-RNA binding sites preferentially clustering around stop codons, suggesting that this region is generally amenable to YTHDF2-mediated RNA degradation by CCR4-NOT recruitment^35^. Since we aimed to test novel effectors that represent diverse mechanisms for RNA degradation, we selected four gRNA validated from the CIRTS-Pin and CIRTS-NY2 experiments that fall over several distinct regions: 5’ UTR-g1, CDS-g9, 3’ UTR-g13, and 3’ UTR-g19. We tested 10 novel CIRTS-degraders with each of the four gRNAs in NIH/3T3 cells, this time normalizing *Pmp22* mRNA levels, as measured by qPCR, to that of a gRNA-matched, CIRTS-GFP-transfected control (**Fig. 2f**).

Several novel CIRTS-degrader fusions facilitated robust *Pmp22* mRNA degradation. Namely, a constitutively active RNaseL truncation (RNaseL^ΔN335^) and RNase4 (with secretion signal peptide removed) generally outperformed Pin as direct CIRTS-RNase fusions targeting *Pmp22* mRNA both in the CDS and select 3’ UTR gRNA landing sites^36^. Additionally, while CIRTS-NY2 outperformed most other purported deadenylase recruiters in terms of on-target degradation, CIRTS fused to zinc finger protein 36 (CIRTS-ZFP36) provided the highest *Pmp22* mRNA knockdown among all tested effectors with both CDS- and 3’ UTR-targeted gRNAs achieving 53% and 68% knockdown with CDS-g9 and 3’ UTR-g13 respectively.

Overall, this screen identified several strong CIRTS-degrader + gRNA pairs representing distinct mechanisms and gRNA landing sites for *Pmp22* mRNA destabilization, and prioritizes several novel effectors (namely ZFP36, RNaseL, and RNase4) for further testing.

### CIRTS-degraders demonstrate target generalizability by degrading *SNCA* mRNA

To further benchmark and validate our novel CIRTS-degraders, we next performed a similar gRNA and effector screening campaign around a second important RNA target. We designed gRNAs that target the *SNCA* mRNA, which is translated into the protein α-synuclein whose dose- and sequence-dependent aggregation within neurons forms occlusions (Lewy Bodies) that are hallmarks and causative factors for a range of neurodegenerative disorders primarily including Parkinson’s disease (PD) and Dementia with Lewy Bodies (**Fig. 3a**)^37^. Importantly, neuronal toxicity associated with virally-delivered *SNCA*-targeting RNAi in rat models led to studies that demonstrated that *SNCA* knockdown should be balanced to approximately 50% in order to properly maintain a level of α-synuclein protein sufficient for essential physiological functions while protecting cells against overexpression^38–40^. Therefore, we were inspired to identify novel CIRTS-degraders capable of balancing *SNCA* expression with lower toxicity than is currently available using genetically encodable RNA-degraders.

**Fig. 3:**
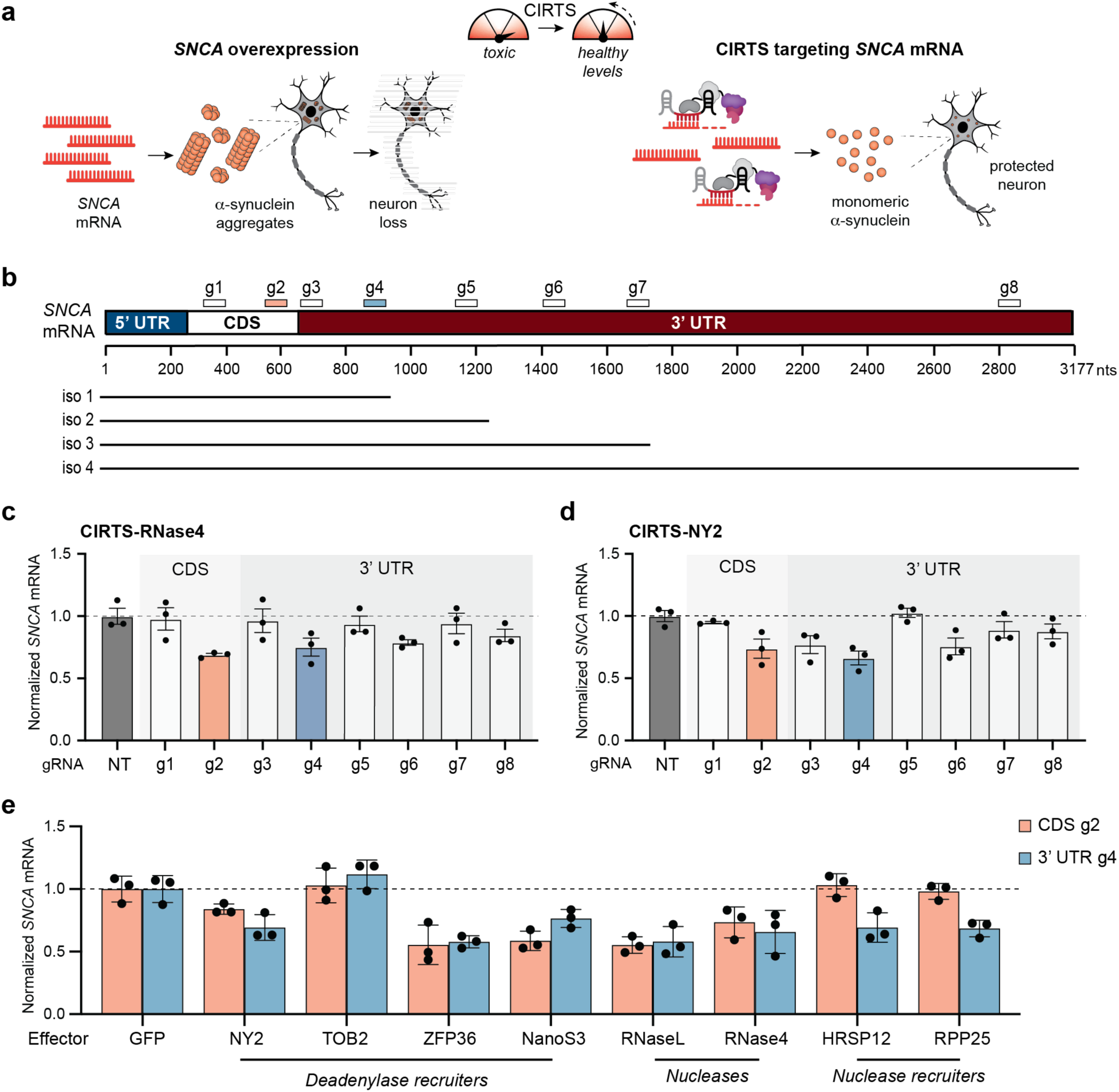
CIRTS-degraders targeting SNCA mRNA. **a**, Schematic detailing neuronal toxicity stemming from increased α-synuclein expression and formation of aggregates (left). Reducing α-synuclein expression by degrading *SNCA* mRNA to reduce α-synuclein aggregates can protect neurons from α-synuclein aggregate-related disease. **b**, Map of the *SNCA* mRNA, with the previously reported 3’ UTR isoforms (iso) shown. gRNA landing sites indicated at the approximate distance in nucleotides (nts) from the 5’ cap. **c-d**, Quantification of *SNCA* mRNA levels as measured by qPCR following transfection with vector encoding CIRTS-RNase4 (**c**) or CIRTS-NY2 (**d**) with indicated gRNAs targeting either the *SNCA* mRNA CDS or 3’ UTR. Data are normalized to CIRTS-matched NT gRNA condition (grey bars). **e**, Quantification of *SNCA* mRNA levels as measured by qPCR following transfection with a CIRTS-degrader panel subset and either CDS g2 or 3’ UTR g4. Data are normalized to the gRNA-matched CIRTS-GFP control. All experiments were performed in HEK293T cells (n = 3 biological replicates). Bar graph values are shown as mean ± SEM with data points. Statistical analyses: were performed using one-way ANOVA with *post-hoc* Dunnett’s multiple comparisons test (See **Source Data** for significance calculations).

We began our effort to identify CIRTS-degraders for *SNCA* mRNA destabilization by designing gRNA that bound to the *SNCA* CDS and 3’ UTR; we did not pursue 5’ UTR-targeting gRNAs, reasoning that the highly structured *SNCA* 5’ UTR would likely preclude efficient gRNA binding (**Fig. 3b**)^41^. Through alternative polyadenylation sites, *SNCA* mRNA can have several 3’ UTR lengths (we define the most abundant isoforms 1 through 4, where each isoform also includes the sequence of the previous isoform(s)). As when we identified lead gRNAs for *Pmp22*, we tested each gRNA by transfection alongside both a direct effector (here CIRTS-RNase4 replaces CIRTS-Pin due to its higher efficiency compared to CIRTS-Pin targeting *Pmp22* mRNA) and an indirect effector (CIRTS-NY2), all normalized to an effector-matched NT gRNA negative control. We carried out these transfections in human HEK293T cells, which natively express *SNCA,* and measured *SNCA* mRNA levels by qPCR 48 hours later.

Transfection with CIRTS-RNase4 and the *SNCA*-targeting gRNA panel revealed that CDS-g2 and 3’ UTR-g4 mediated significant *SNCA* transcript knockdown, albeit at modest (∼25-30%) levels (**Fig. 3c**). Similar results were observed when CIRTS-NY2 was transfected alongside the *SNCA* gRNA panel, again with CDS-g2 and 3’ UTR-g4 generating modest but significant levels of *SNCA* mRNA knockdown (**Fig. 3d**). Notably, the 3’ UTR gRNA outperformed the CDS gRNA, consistent with 3’ UTR targeting preference we observed with *Pmp22*-targeting CIRTS-NY2.

To test if the other novel CIRTS-degraders that efficiently knocked down *Pmp22* could also be programmed to target *SNCA*, we tested a subset of both nuclease and deadenylase recruiting effectors around both CDS-g2 and 3’ UTR-g4 (**Fig. 3e**). Overall, we found that RNaseL^ΔN335^ and ZFP36 performed the best for both direct and indirect effectors, respectively, with knockdown efficiencies around 40% for all conditions. However, while CIRTS-ZFP36 alone mediated a therapeutically relevant ∼70% knockdown on *Pmp22* without further optimization, *SNCA* degradation proved to be more resistant, with a maximum ∼45% degradation achieved with the same construct. Given this therapeutic potential, paired with its lack of intrinsic catalytic activity, we hypothesized that the CIRTS-ZFP36 could further be engineered to yield a CIRTS-degrader with an efficacy on par with direct RNase targeting, but with greater selectivity.

### Optimizing CIRTS-ZFP36 for *SNCA* knockdown

To improve the selectivity of CIRTS-ZFP36, we first tested whether we could remove the ZFP36 effector protein’s ability to engage its native RNA targets. ZFP36 (also known as TTP) performs many important roles in development and managing inflammatory responses by repressing protein expression via binding to AU-rich elements (AREs) in 3’ UTR regions and triggering target transcript degradation through CCR4-NOT recruitment^42,43^. ZFP36 binds AREs through two CCCH-type zinc-finger domains (amino acids 100 to 174; **Fig. 4a**). This RNA-binding domain (RBD) is flanked by N-terminal and C-terminal domains (NTD and CTD respectively) that each mediate contacts with CCR4-NOT complex members and contribute to RNA degradation^44^. To inactivate the potential for CIRTS-ZFP36 to bind to AREs we pursued three strategies: 1) an RBD point mutation, F126N, which has been reported previously to abolish ZFP36-RNA binding^45^; 2) fusion of the ZFP36 CTD to CIRTS, as the CTD makes important contacts with both CNOT1 and CNOT9 and in tethering reporter assays can function independently as an RNA degrader; and 3) substitution of the ZFP36 RBD with the CIRTS β-defensin3 and TBP6.7 proteins flanked by GGS linkers to conserve the proposed spatial cooperativity between the ZFP36 NTD and CTD.

**Fig. 4:**
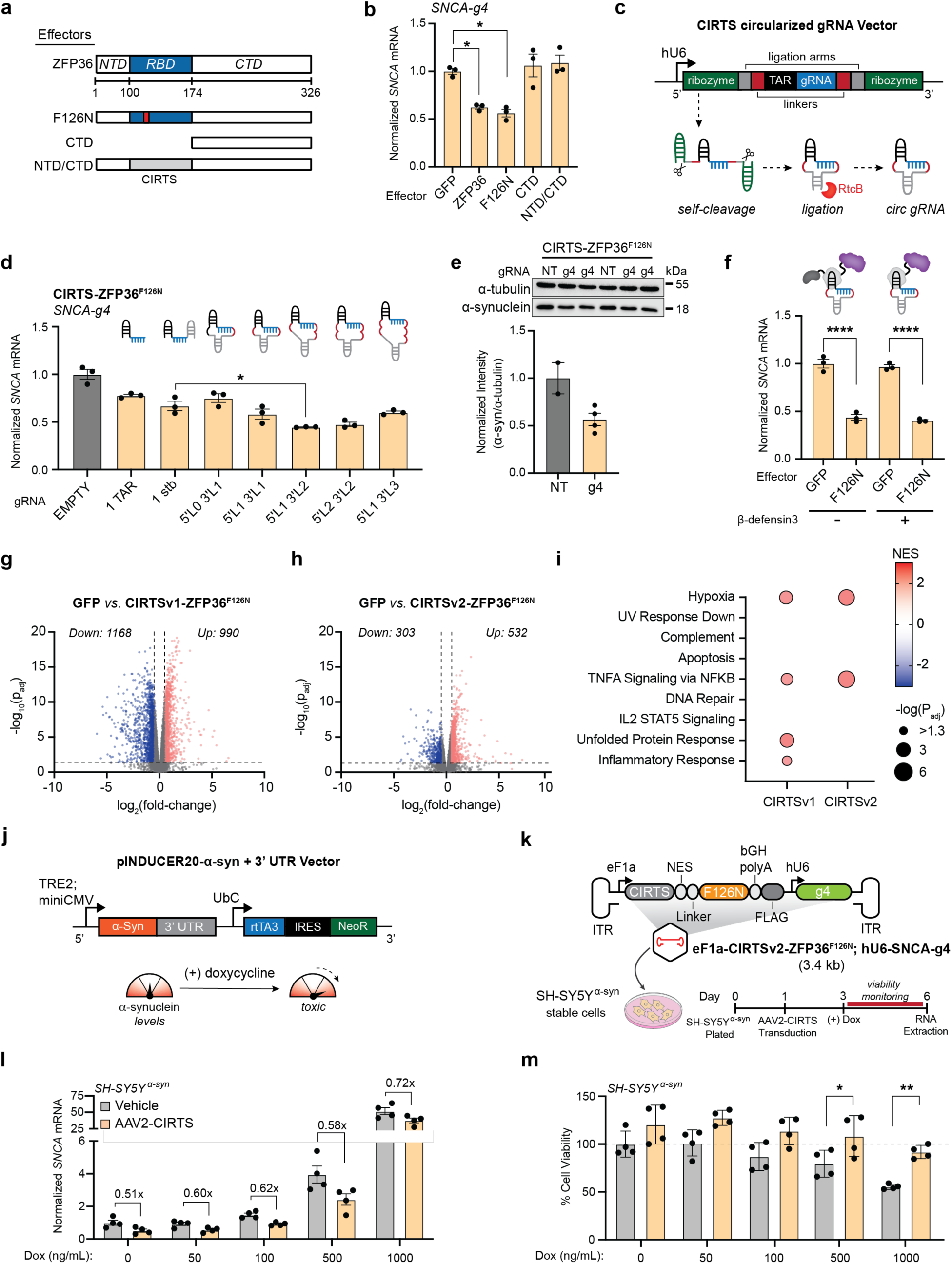
Optimizing CIRTS-ZFP36 protein and gRNA for knockdown efficiency and specificity. **a**, Top: map for the ZFP36 protein chain with specific N-terminal domain (NTD), RNA-binding domain (RBD), and C-terminal domain (CTD) highlighted with amino acid positions noted. Bottom: Three engineered ZFP36 effector variants used as CIRTS fusions: F126N includes a phenylalanine to asparagine substitution in the RBD; CTD includes only the CTD domain; and NTD/CTD substitutes the RBP with the CIRTS amino acid sequence. **b**, Comparison of engineered CIRTS-ZFP36 variants for their ability to degrade *SNCA* mRNA, measured by qPCR, when expressed alongside SNCA-g4. *SNCA* mRNA abundance is normalized to a CIRTS-GFP negative control expressed with SNCA-g4. **c**, The circular CIRTS gRNA expression cassette inspired by the Tornado circular RNA expression system. **d**, Comparison of several SNCA-g4 gRNA stabilization methods and circular gRNA linker lengths on CIRTS-ZFP36^F126N^-mediated knockdown of *SNCA* mRNA. Data are normalized to cells transfected with a vector expressing CIRTS-ZFP36^F126N^ and an empty gRNA expression cassette (i.e.; hU6 promoter only). **e**, Quantification of *SNCA* mRNA abundance as measured by qPCR when the indicated effector is fused with either CIRTS with β-defensin3 (CIRTSv1) or CIRTS without β-defensin3 (CIRTSv2) and expressed alongside the 5’L1 3’L2 circular SNCA-g4 gRNA. Data are normalized to cells transfected with the gRNA-matched CIRTSv1-GFP control. **f**, Protein levels of α-synuclein, assessed via western blot 48 hrs post-transfection with vector encoding CIRTSv2-ZFP36^F126N^ and either NT gRNA or SNCA-g4 both with 5’L1 3’L2 circular modification. α-tubulin was used as the loading control and α-synuclein protein abundance was normalized to the effector-matched NT-gRNA control. **g-h**, Volcano plot analysis of enriched and deenriched transcripts for CIRTSv1-ZFP36^F126N^ + NT-gRNA (**g**) or CIRTSv2-ZFP36^F126N^ + NT-gRNA (**h**) conditions versus GFP + NT-gRNA-NT. In (**g**), 13,683 total transcripts were detected, with 990 transcripts significantly enriched and 1168 transcripts significantly deenriched in the CIRTSv1-ZFP36^F126N^ condition versus the control GFP condition. In (**h**), 532 transcripts were significantly enriched and 303 transcripts significantly deenriched in the CIRTSv2-ZFP36^F126N^ condition versus the control GFP condition. Cutoffs: p_adj_ < 0.05, fold-change > 42%. **i**, Hallmark MSigDB Gene Set Enrichment Analysis of transcripts meeting significance and fold-change cutoffs (**g** and **h**). Pathways relating to general stress and immune responses are shown, with a full list of significant pathways reported in **Supplementary Fig. 5a**. Both normalized enrichment score (NES) and p-value are reported. **j**, Map for Tet-On inducible *SNCA* mRNA with 3’ UTR expression vector (pIND-α-syn + 3’ UTR) (TRE2 – Tet Responsive Element 2, UbC – human ubiquitin C promoter, rtTA3 - reverse tetracycline-controlled transactivator 3). **k**, AAV vector map encoding CIRTSv2-ZFP36^F126N^ driven by eF1a promoter and hU6-circ-SNCA-g4. Below is the experimental schematic for AAV2-CIRTS experiments in SH-SY5Y cells stably integrated with pIND-α-syn + 3’ UTR (SHSY5Y^α-syn^). **l**, *SNCA* mRNA levels measured by qPCR from RNA isolated from SHSY5Y^α-syn^ cells 72 h after treatment with Dox at the indicated dose. Cells were either treated with PBS (vehicle) or AAV2-CIRTS in PBS 48 h before Dox treatment. SNCA mRNA levels are normalized to cells treated with 0 ng/mL Dox and vehicle. **m**, Viability of SHSY5Y^α-syn^ cells measured by WST-8 assay 72 h after treatment with Dox at the indicated dose. Cells were either treated with PBS (vehicle) or AAV2-CIRTS in PBS 48 h before Dox treatment. Viability percentages were normalized to cells treated with 0 ng/mL Dox and vehicle. All experiments except (l) and (m) were carried out in HEK293T cells (n = 3 or more biological replicates, except negative control in (f) which is n = 2). Bar graph values are shown as mean ± SEM with data points. Statistical analyses: one-way ANOVA with *post-hoc* Dunnett’s multiple comparisons (b), (d), or (f). Two-way ANOVA with *post-hoc* Sidak’s multiple comparisons (m) (see **Source Data** for significance calculations). *\*P* < .05, *\*\*P* < .01 and *\*\*\*\*P* < .0001.

We tested each CIRTS-ZFP36 variant’s ability to degrade *SNCA* mRNA when transfected with SNCA-g4; cells transfected with CIRTS-GFP paired with SNCA-g4 were used as the control (**Fig. 4b**). We found that the F126N mutation (CIRTS-ZFP36^F126N^) did not significantly impact CIRTS-ZFP36’s ability to degrade the *SNCA* mRNA, supporting our hypothesis that deadenylase recruiters can function as effectors independently from their own RNA-binding. This result supports previous findings that do not report the *SNCA* transcript as a target of ZFP36 in HEK293 cells by photoactivatable ribonucleoside cross-linking and immunoprecipitation (PAR-CLIP)^46^. In contrast, both the CIRTS-CTD and NTD-CIRTS-CTD designs failed to degrade the *SNCA* transcript. Therefore, we focused on continued optimization of CIRTS-ZFP36^F126N^ as the primary effector. Because ZFP36 natively functions in both the nucleus and cytosol, we also tested if a localization tag appended to the CIRTS-ZFP36^F126N^ protein impacted RNA degradation. We found that the nuclear export signal (NES) promoting cytosolic localization outperformed both the nuclear localization signal (NLS) alone and a combination of both tags (NES + NLS) (**Supplementary Fig. 2**).

To achieve a >50% reduction of *SNCA* levels with CIRTS-ZFP36^F126N^, we reasoned that we would need to improve other aspects of the CIRTS design. CIRTS and other similar modalities which utilize gRNA for target engagement have achieved improved performance through engineered improvements in gRNA stability, expression, and localization within the cell^47,48^. An engineered tRNA promoter (hCtRNA) intended to increase cytoplasmic gRNA localization reduced SNCA knockdown (**Supplementary Fig. 3**). We therefore pursued gRNA circularization, which utilizes tornado ribozymes flanking the gRNA to self-cleave and expose a substrate for intracellular RNA ligase RtcB to connect the 5’ and 3’ ends of the gRNA to improve stability against exonucleases within the cell (**Fig. 4c**)^49^.

We tested this gRNA design against CIRTS-ZFP36^F126N^ expressed with an unstabilized *SNCA-*targeting 3’ UTR-g4 containing only a 5’ TAR hairpin and 3’ gRNA sequence, as well as our linear stabilized gRNA design that contains a stable hairpin (1 stb) 3’ to the gRNA sequence. The first design (5’ L0 3’L1) only features a small 9-nt linker between the RNA sequence and the 3’ ligation arm, and no extra sequence between the TAR hairpin and the 5’ ligation arm, which we found to marginally impair *SNCA* knockdown compared to the 1 stb design. We reasoned that increasing the linker size between the guide sequence and 3’ ligation arm to 18 or 27 nt (3’L2 and 3’L3 respectively) and adding similar linkers between the TAR hairpin and 5’ ligation arm (5’L1 and 5’L2) may improve gRNA circularization or CIRTS and/or target engagement. We tested combinations of these linker designs and found that *SNCA* knockdown was highest (∼60%) with the gRNA featuring a 9-nt linker on the gRNA 5’ end and 18-nt linker on the gRNA 3’ end, with diminishing results at longer linker lengths (**Fig. 4d**).

With a further improved and self-stabilized circular CIRTS gRNA design (5’L1 3’L2) in hand we next asked if this new CIRTS gRNA design still requires the β-defensin3 protein for on-target activity. Originally, we hypothesized that the cationic β-defensin3 enabled CIRTS using the single TAR gRNA design to achieve on-target binding by protecting the gRNA or aiding in on-target engagement. We tested the contribution of β-defensin3 with the new 5’L1 3’L2 circular gRNA (circ-gRNA) design by transfecting CIRTS (+/-) β-defensin3 (i.e., TBP6.7 only in the (-) β-defensin3 construct) alongside the optimized SNCA-g4 circ-gRNA with either GFP or ZFP36^F126N^ as the effector domain (**Fig. 4e**).

We found that the presence of β-defensin3 did not impact *SNCA* knockdown suggesting that while β-defensin3 may have contributed some amount of gRNA-stabilization in the original CIRTS design, this stabilization was not necessary with the self-stabilized circ-gRNA. The opportunity to exclude β-defensin3 from future CIRTS designs brings CIRTS’ size to 102 amino acids, not including effectors, positioning CIRTS as a highly compact, programmable RNA-binding platform. We named this new TBP6.7-effector fusion CIRTS design with circ-gRNA “CIRTSv2” (the original β-defensin3-TBP6.7-effector fusion CIRTS design is referred to as “CIRTSv1” for the remainder of the manuscript). We next confirmed that *SNCA* knockdown with our optimized CIRTSv2 system results in a reduction in α-synuclein protein levels in HEK293T cells. Western blot analysis agreed with the qPCR results, showing ∼50-60% knockdown, within the demonstrated therapeutically relevant window for *SNCA* dosage control (**Fig. 4f**).

We next sought to determine if the CIRTSv2 protein design and optimal circularized gRNA also improved the OT degradation of *SNCA* mRNA for other CIRTS-degraders as well. To this end we tested both deadenylase-recruiting and nuclease effectors (NY2, TOB2, and RNase4) with the CIRTSv1 design and linear 1 TAR 1 stb gRNA and CIRTSv2 design with circ-gRNA with SNCA-g4 and compared *SNCA* mRNA levels with CIRTSv2-GFP-transfected cells (**Supplementary Fig. 4a**). We found that the *SNCA* mRNA knockdown improved approximately 20% for each effector, but ZFP36^F126N^ still possessed the highest degradation activity. We also compared the *SNCA* mRNA knockdown mediated by ZFP36^F126N^ fused to either CIRTSv2 or dCas13d (both with NES localization tag) when directed by SNCA-g4 (**Supplementary Fig. 4b**). We found CIRTSv2-ZFP36^F126N^ mediated significantly greater *SNCA* mRNA knockdown compared to dCas13d-ZFP36^F126N^, potentially due to Cas13d’s reported degradation deficiencies when used with an NES tag^50^. This result suggests CIRTSv2 is a better choice for programmable cytoplasmic mRNA binding and platform for directing deadenylase-recruiting effectors.

With the optimized CIRTSv2-ZFP36^F126N^ in hand, we next moved to test our hypothesis that an RNA-degradation platform with an indirect effector could achieve a superior off-target profile compared to direct degrader technologies, such as Cas13d. We also were curious as to whether including or excluding β-defensin3 from the CIRTS protein (i.e., CIRTSv1 vs. CIRTSv2) would impact the specificity profile as β-defensin3’s cationic charge may increase non-specific RNA binding.

To answer these questions, we returned to the RNA-seq experiment detailed in **Fig. 1a** and compared CIRTSv1-ZFP36^F126N^ and CIRTSv2-ZFP36^F126N^ vector transfection alongside a NT gRNA into HEK293T cells with the same GFP and NT gRNA condition used for Cas13d and shRNA off-target analysis. We found marked decreases in the number of transcripts reaching our significance and fold-change thresholds in both CIRTS conditions, as compared with the Cas13d and shRNA conditions. In the CIRTSv1-ZFP36^F126N^ condition, we measured approximately 30-50% fewer transcripts with significantly increased (990) or decreased (1168) expression compared with the Cas13d and shRNA conditions (**Fig. 4g**). Additionally, in the CIRTSv2-ZFP36^F126N^ condition, removal of β-defensin3 appears to further decrease broad, non-specific degradation with only 303 transcripts measured to be significantly downregulated compared to GFP post-transfection (**Fig. 4h**). When compared with 2145 transcripts for shRNA, 2348 transcripts for Cas13d, and 1168 transcripts for CIRTSv1, CIRTSv2 has 86%, 87%, and 74% fewer negatively perturbed transcripts than leading genetically encodable RNA-degradation technologies (77%, 80%, and 61% fewer, respectively, when upregulated transcripts are included).

We also subjected these sequencing results to the same GSEA analysis conducted for the shRNA and Cas13d comparisons (**Supplementary Fig. 5a**). Comparing results from pathways associated with generalized stress and immune responses, we found that both CIRTSv1-ZFP36^F126N^ and CIRTSv2-ZFP36^F126N^ conditions resulted in fewer significantly enriched pathways fitting these criteria (**Fig. 4i**). Interestingly, the presence of β-defensin3 in the CIRTSv1-ZFP36^F126N^-treated cells seems to uniquely trigger an unfolded protein and inflammatory response, potentially due to β-defensin3’s natural extracellular immune function and poor folding in the cytoplasm without access to stabilizing disulfide bonds^51^. These findings, together with the superior specificity profile, indicate that CIRTSv2 deployed with circ-gRNA improves upon the current CIRTS-degrader design and should be the preferred CIRTS-degradation platform moving forward.

We were also curious if the F126N mutation in the ZFP36 effector adequately reduced ZFP36 RNA binding to its native target transcripts within the cell. We compared the transcripts detected in our RNA-seq experiment that were significantly perturbed in the GFP vs. CIRTSv1-ZFP36^F126N^ and CIRTSv2-ZFP36^F126N^ conditions to transcripts reported to interact with ZFP36 in a previously published PAR-CLIP dataset^46^. From the published ZFP36 target data, we found 1645 binding events measured on mRNA, with 1492 of those also detected in our RNA-seq dataset. Comparing those 1492 transcripts with the transcripts found to be significantly lower in abundance in the GFP vs. CIRTSv1-ZFP36^F126N^ and CIRTSv2-ZFP36^F126N^ conditions – the expected outcome of off-target ZFP36^F126N^ binding – we found only four transcripts common to all three datasets, making the likelihood that the ZFP36^F126N^ effector itself was mediating off-target degradation unlikely (**Supplementary Fig. 5b**). Additionally, we found 11 transcripts shared between the ZFP36 binding dataset and the population of significantly increased transcripts detected in both the GFP vs. CIRTSv1-ZFP36^F126N^ and CIRTSv2-ZFP36^F126N^ conditions, further suggesting that the ZFP36^F126N^ effector likely did not impact native ZFP36 regulatory targets (**Supplementary Fig. 5c**).

Next, we compared each RNA-degradation modality paired with a NT and *SNCA*-targeting gRNA or spacer sequence to assess whether each modality could achieve significant *SNCA* knockdown compared to the broad transcriptome. First, we validated that the SNCA-g2 and SNCA-g4 gRNA sequences could function as shRNA spacers and induce significant *SNCA* transcript knockdown (**Supplementary Fig. 6a**). We repeated a similar experiment with Cas13d containing both the NES and NLS localization tags and found only Cas13d NLS produced *SNCA* knockdown >50% with both SNCA-g2 and SNCA-g4 gRNA (**Supplementary Fig. 6b**). We then compared each RNA-degradation modality by *SNCA* transcript abundance with both the NT and SNCA-g4 gRNA or spacer sequence normalized to *SNCA* transcript levels measured in cells transfected with the GFP + NT-gRNA control vector and found each modality induced significant *SNCA* knockdown compared to both the GFP + NT-gRNA control and effector-matched + NT-gRNA control (**Supplementary Fig. 6c**). The RNA isolated from each effector-matched + NT-gRNA and SNCA-g4 condition were then subjected to NGS and transcript abundance was compared between effector-matched NT-gRNA and SNCA-g4 treatments for 13,683 total transcripts detected across all conditions similar to the GFP + NT-gRNA control vs degrader + NT-gRNA experiments.

Whole transcriptome analysis between each effector-matched NT-gRNA vs SNCA-g4 condition revealed the *SNCA* mRNA was detected at significantly lower abundance after treatment with SNCA-g4 in conjunction with each modality except CIRTSv1-ZFP36^F126N^ where the associated log_2_(fold-change) of −0.51 was just shy of the −0.58 cutoff (**Supplementary Fig. 6d**). Unfortunately, off-target analysis in these comparisons is complicated by α-synuclein’s essential participation in many pathways, which make assigning off-target effects to be due to α-synuclein knockdown or modality difficult. In support of this conjecture, CIRTSv1-ZFP36^F126N^ NT gRNA vs. SNCA-g4 had the fewest number of detected transcripts significantly perturbed by far (105 down/382 up, compared to 762/666, 1322/1596, and 968/1035 for shRNA, Cas13d, and CIRTSv2-ZFP36^F126N^, respectively), while also achieving the lowest *SNCA* knockdown measured in the experiment across all comparisons.

To gauge if the *SNCA* knockdown mediated by CIRTSv2-ZFP36^F126N^ via AAV-delivery could be physiologically relevant and maintained even at higher *SNCA* mRNA abundances common in α-synuclein-related disease, we next turned to test CIRTSv2-ZFP36^F126N^ in an engineered α-synuclein overexpression cellular model^52^. To create a cell line that overexpressed *SNCA* mRNA targetable by 3’ UTR-targeting SNCA-g4, we modified a previously reported doxycycline-inducible α-synuclein overexpression lentiviral vector built upon the pINDUCER platform and cloned in the human *SNCA* 3’ UTR isoform 3 downstream from the α-synuclein CDS making a novel vector we named pIND-α-syn + 3’ UTR (**Fig. 4j**)^53^. SH-SY5Y cells stably integrated with the pIND-α-syn + 3’ UTR construct (termed SHSY5Y^α-syn^ cells) were then generated by lentiviral transduction and subsequent clonal selection.

Because SH-SY5Y cells are generally not amenable to transient transfection, we also designed an AAV vector encoding both the CIRTSv2-ZFP36^F126N^ protein and SNCA-g4 circ-gRNA sequence driven by constitutive eF1a and hU6 promoters respectively to allow efficient delivery and test the CIRTSv2-ZFP36^F126N^ platform as delivered by therapeutically relevant AAV (**Fig. 4k**). We then packaged the CIRTS AAV vector into AAV2 viral particles (AAV2-CIRTS)^54^. Since different Dox concentrations should produce a range of *SNCA* overexpression amounts and subsequent cellular toxicities we transduced stable SHSY5Y^α-syn^ cells with AAV2-CIRTS and, after 48 h to allow stable CIRTS + gRNA expression, we subjected SHSY5Y^α-syn^ cells to increasing Dox concentrations and analyzed *SNCA* mRNA levels and cell viability 72 h post-Dox induction.

In cells treated with vehicle (phosphate buffered saline; PBS) we observed 1.5-fold, 4-fold, and 50-fold increases to *SNCA* mRNA abundance by qPCR at 100, 500, and 1000 ng/mL Dox respectively compared to the 0 ng/mL Dox condition demonstrating the stable SHSY5Y^α-syn^ cells could produce a range of *SNCA* overexpression levels even if higher Dox amounts led to greater than physiological *SNCA* mRNA abundance (**Fig. 4l**). We found that, in SHSY5Y^α-syn^ cells transduced with AAV2-CIRTS, *SNCA* mRNA levels were generally lower compared to the vehicle-treated cells suggesting CIRTSv2-ZFP36^F126N^ could be functionally delivered by AAV to degrade *SNCA* mRNA. Relative *SNCA* mRNA knockdown did diminish somewhat with increasing *SNCA* expression with the highest knockdown (∼50%) observed in the 0 ng/mL Dox condition, however, AAV2-CIRTS treatment maintained therapeutically relevant *SNCA* knockdown (>40%) even at 4-fold *SNCA* mRNA overexpression demonstrating AAV2-CIRTS’s ability to buffer a range of *SNCA* mRNA dosages relevant to α-synuclein-related disease such as *SNCA* genomic duplication or triplication in Parkinson’s disease^55,56^.

Furthermore, we assessed the same treated cell populations’ overall viability prior to RNA isolation since similar α-synuclein overexpression SH-SY5Y models have reported reduced cellular proliferation at higher α-synuclein levels and we were curious if AAV2-CIRTS treatment reduced this phenotype (**Fig. 4m**). Indeed, we measured lower percentages of viable vehicle-treated SHSY5Y^α-syn^ cells at 500 and 1000 ng/mL Dox compared to the no Dox control (80% and 55% respectively). Gratifyingly, we also observed a significantly higher percentage of viable cells in the AAV2-CIRTS treatment condition at the same 500 and 1000 ng/mL Dox concentrations (109% and 92% respectively). While this experiment is an imperfect proxy for physiological effects of *SNCA* overexpression as greater than physiologically relevant *SNCA* doses are needed to induce a significant phenotype, the positive impact AAV2-CIRTS transduction has on SHSY5Y^α-syn^ cells despite the high *SNCA* expression supports the potential of CIRTSv2-ZFP36^F126N^ as a therapeutic regulator of mRNA dosage especially in α-synuclein dosage-related disease.

Finally, to gauge if the CIRTSv2-ZFP36^F126N^ degrader could serve as a general platform for RNA knockdown we next designed 3’ UTR targeting gRNA specific for several oncogenic transcripts such as NF-κB, B4GALNT1, and CCND1 as well as gRNA specific to UCA1, an oncogenic long noncoding RNA (lncRNA) that has been shown to be polyadenylated and, therefore, likely amenable to degradation by deadenylase recruiting effectors^57^. We tested each gRNA for OT RNA knockdown by qPCR compared to CIRTSv2-ZFP36^F126N^ expressed with NT gRNA (**Supplementary Fig. 7**). For each target transcript, at least one of the two gRNAs tested induced significant on-target knockdown, and at least one gRNA induced >50% knockdown for every target except CCND1. These results demonstrate CIRTSv2-ZFP36^F126N^ competently mediates knockdown for several oncogenic mRNAs and one lncRNA, and suggests that CIRTSv2-ZFP36^F126N^ can function as a general, programmable RNA-degrader.

## Discussion

Recruiting an endogenous RNA regulator, rather than applying an exogenous nuclease, resolves several of the constraints that have limited genetically encodable, programmable RNA degradation. Because CIRTSv2–ZFP36^F126N^ has no intrinsic catalytic activity and minimal nonspecific RNA affinity, its RNA knockdown capacity remains primarily dependent on guide-directed recruitment rather than nuclease-mediated RNA engagement and catalytic cleavage. The consequence of this mechanistic strategy is selectivity, as revealed by reduced global perturbation as compared to shRNA or Cas13d, both of which enriched stress- and apoptosis-associated transcripts from expression alone.

AAV2 delivery of CIRTSv2–ZFP36^F126N^ to SH-SY5Y cells that express four-fold higher levels of SNCA than wild-type cells reduced *SNCA* mRNA by over 40% and improved viability by approximately 30%, establishing that a fully human, non-catalytic degrader can reach therapeutically meaningful knockdown through a clinically relevant vector. The 459-amino-acid total size leaves more than 1 kb of AAV capacity for additional guides or regulatory elements. Targeting the 3′ UTR also raises a possibility unavailable to CDS-restricted approaches: selective suppression of long-3′ UTR SNCA isoforms, each of which may contribute differentially to Parkinson’s pathology^58^.

While compelling, there are several limitations of this current work that warrant further investigation. Specificity and toxicity comparisons in HEK293T cells are an imperfect proxy for the cellular contexts in which these tools are deployed, and the relative advantage over Cas13d and shRNA will need confirmation *in vivo* and in pooled viral screening formats where effector dosage varies widely across cells. The question of whether the knockdown levels achieved here translate to phenotypic rescue in genetic CMT1A and Parkinson’s models likewise remains open. However, more broadly, this work supports a view of the human RBP repertoire as a largely unmined source of programmable effectors.

## Methods

### General cloning

Gibson Assembly (GA) was used to clone all plasmids used for transient transfection in this study. Primers and gBlocks were ordered from IDT. Polymerase chain reaction (PCR) fragments used for GA were amplified with Q5 DNA Polymerase (NEB). After GA, plasmids were transformed into chemically competent DH10β Escherichia coli and after a 1 h outgrowth in 2× YT media, were plated on antibiotic agar plates to select single plasmid sequences. Plasmids were sequenced by the University of Chicago Comprehensive Cancer Center DNA Sequencing and Genotyping Facility.

All effector sequences (see **Supplementary Table 3**) were amplified from gBlocks for cloning into CIRTS plasmids. All plasmids used in this study are listed in **Supplementary Table 1** with links to fully annotated vectors and are available upon request. Key plasmids will be made available through Addgene.

### Cloning viral vectors

Cloning for lentiviral and AAV transgene plasmids was conducted via restriction enzyme (all from NEB) cloning to replace parts in published vectors. For building the lentiviral pIND-α-syn + 3’ UTR vector, we started from pINDUCER20-α-Syn (a gift from Huda Zoghbi; Addgene plasmid # 92200). The *SNCA* 3’ UTR isoform 3 sequence was amplified from a gBlock (IDT) as the longest isoform was unable to be synthesized or amplified from cDNA. We amplified isoform 3 using the following primers (F: AGAAGCTGATCAGCGAGGAGGACCT R: TGGGTATTCGAAATTCATGGTCGAATATTATTTATTGTCA) and cloned the 3’ UTR into pINDUCER20-α-Syn using BclI and BstBI restriction enzymes. Ligation was carried out with T4 DNA ligase (NEB) at 16°C for 16 h. Ligated plasmid was then transformed into chemically competent NEB stable *E. coli* for plating and antibiotic selection at 30°C. Similarly, for AAV2-CIRTS, the pX601–SaCas9–gRNA vector (Addgene, #61591) was modified to replace the CMV promoter with eF1a by XbaI and AgeI digestion, and SaCas9–gRNA was replaced by CIRTSv2-ZFP36^F126N^; hU6-SNCA-g4 by AgeI and EcoRI digestion.

### Mammalian cell culture

NIH/3T3, HEK293T, and SH-SY5Y cells (all from ATCC) were maintained using Dulbecco’s modified Eagle’s medium (DMEM) (l-glutamine, high glucose, sodium pyruvate, phenol red; Corning) supplemented with 10% fetal bovine serum (FBS; Gibco) and 1% penicillin/streptomycin (Gibco) with additional 1x MEM non-essential amino acids solution (Gibco) for SH-SY5Y cells specifically. For all experiments involving inducible *SNCA*-overexpression SH-SY5Y cells Tet-system approved FBS (Gibco) was used for complete media. Cells were grown at 37°C and 5% CO2. For transfections and transductions, 1% penicillin/streptomycin was omitted. For all experiments, cells had undergone fewer than 18 passages. All cell lines tested negative for mycoplasma contamination. For passaging SH-SY5Y cells, cells in suspension were concentrated by centrifugation at 300 xg for 3 min and combined with adherent cells after trypsin-dissociation.

### Plasmid transient transfection

For experiments in NIH/3T3, cells were plated on a clear 96-well plate (Corning) 24 hrs before transfection in a final volume of 80 μl of complete media per well which grew to approximately 70% confluency by time of transfection. 125 ng of gRNA-CIRTS plasmid was transfected for each condition. Transfections were completed with 0.5 μl Lipofectamine LTX reagent (Invitrogen) and 0.1 μl PLUS reagent per well using Opti-MEM I Reduced Serum Medium (Thermo Fisher Scientific) for dilution of the plasmids and lipofectamine following the manufacturer’s instructions. Approximately 24 h after transfection, 40 μl of media was removed from each well and replaced with 40 μl fresh DMEM + 10% FBS.

For experiments in HEK293T, cells were plated on either a clear 24-well plate (qPCR experiments) or a clear 12-well plate (western blot or RNA-seq experiments) 24 hrs before transfection. For 24-well plates a final volume of 500 μl of complete media per well was used and for 12-well plates a final volume of 1 mL per well was used. Cells were plated so that they grew to a confluency of approximately 70% by time of transfection. For the 24-well plates, 750 ng of gRNA-CIRTS plasmid was transfected for each condition and transfections were completed with 1.5 μl Lipofectamine 2000 (Invitrogen) per well using Opti-MEM I Reduced Serum Medium for dilution of the plasmids and lipofectamine following the manufacturer’s instructions. For the 12-well plates, 1250 ng of gRNA-Cas13d, gRNA-GFP, shRNA-GFP, or gRNA-CIRTS plasmid was transfected for each condition and transfections were completed with 3.0 μl Lipofectamine 2000 per well using Opti-MEM I Reduced Serum Medium for dilution of the plasmids and lipofectamine following the manufacturer’s instructions. Approximately 24 h after transfection, for both 24-well and 12-well plates the media was completely replaced with fresh DMEM + 10% FBS.

### RNA Sequencing

Total RNA was harvested 48 hrs after transfection and isolated using the RNeasy Mini Kit (QIAGEN). After RNA isolation, the isolated RNA pools were subjected to polyA capture using the KAPA mRNA Capture Kit (Roche) following manufacturer’s instructions. The enriched mRNA was reversed transcribed, amplified, and ligated to dual-index sequencing adapters with the KAPA mRNA HyperPrep Kit (Roche, KK8581) following the manufacturer’s protocol. Before sequencing, DNA library quality was verified with high sensitivity fragment analyzer assay. The libraries were sequenced with an Illumina NovaSeqX and a 10B-300 flowcell with a targeted sequencing depth of approximately 15 million reads per library.

### RNA Sequencing Data Analysis

Sequencing reads were mapped to the *Homo sapiens* GRCh38 reference genome using STAR^59^, version 2.7.9a. Aligned reads were then quantified using Salmon, version 1.4.0^60^. After read mapping with Salmon, the tximport package described by Soneson *et. al.*^61^ was used to read Salmon outputs into the R environment and annotation data from Gencode V38 was used to summarize data from transcript-level to gene-level. Filtering was then performed to isolate protein-coding genes detected at greater than 1 count per million in a majority of samples which resulted in 13,683 detected genes. The SNRPA gene was excluded in all conditions including CIRTS transfection due to sequence overlap with the TBP6.7 sequence. Finally, the counts were normalized by library sizes with trimmed mean of M-values (TMM) normalization within experimental runs. To identify differentially expressed genes, precision weights were applied to TMM-normalized gene counts based on within-group sample-level variance and gene-level mean-variance trends using VOOM^62^. The count data was fitted to a gene-wise linear model with group status as a coefficient, and contrasts were specified for comparisons of interest. The Limma empirical Bayes method was used to estimate the posterior odds of differential expression (|logFC| > 0) after adjusting for gene-level posterior residual standard deviations^63^. Significant differentially expressed genes were decided with minimum absolute fold change of 1.5 (|logFC| > 0.58) and false-discovery rate (FDR) of 0.05. Gene set enrichment analysis was carried out using the Hallmark MSigDB collection using previously described methods^24^.

### gRNA sequence design

A gRNA sequence represents the reverse-complementary RNA sequence for the desired binding site on the target mRNA. In order to generate gRNA sequences with a higher chance of success for specific target engagement, we recommend comparing the results for several available gRNA prediction programs listed below as well as filtering out suggested gRNA that (i) contain a run of five or more uracil, as this represents a transcription termination sequence for RNA polymerase III encoded on the DNA; (ii) contain no significant internal secondary structure, as predicted by programs such as RNAfold, to preclude pair with the target; and (iii) contain no significant off-target binding sites in the transcriptome, as predicted by NCBI Blast analysis.

Three programs were used in combination to generate gRNA sequence candidates. Candidate gRNA sequences were suggested for a given target mRNA by both Cas13design (where the generated 23 nt gRNA was extended to 40 nt on the target by prioritizing the parameters above) and the Soligo tool offered in the Sfold package, where the oligo length was set to 40 nt. Finally, regions in the target mRNA with existing structures requiring low energy to open (i.e., higher probability that the target region will be unpaired) were predicted with RNAfold. The two gRNA sequence lists, rank-ordered by Cas13design and Soligo, respectively, were compared for overlap, with priority given to similar sequences overlapping in each list that were predicted to bind in a low-energy target region predicted by RNAfold. For sequences of all gRNA used in this study, see **Supplementary Table 2**.

RNAfold^64^: http://rna.tbi.univie.ac.at/cgi-bin/RNAWebSuite/RNAfold.cgi;

Cas13design^65^: https://cas13design.nygenome.org/;

Soligo^66^: https://sfold.wadsworth.org/cgi-bin/soligo.pl.

### RT-qPCR

For experiments in both NIH/3T3 and HEK293T cells, plating and transfection were performed as previously described. Total RNA was harvested 48 h after transfection and isolated using the RNeasy Mini Kit (QIAGEN). After isolation, RNA concentrations were measured by nanodrop analysis and adjusted to be equal among an experimental group before being reverse transcribed to complementary DNA using the PrimeScript RT Reagent Kit (TaKaRa). All qPCR reactions were run at 20 μl volumes in a 384-well plate (Applied Biosystems) with at least 3 biological replicates and at least 2 technical replicates for each biological replicate using PowerUp SYBR Master Mix (Thermo Scientific) and amplified on a QuantStudio 6 (Thermo Scientific). The qPCR primers were either identified based on previous publications or verified for specificity using NCBI Primer BLAST. Expression levels were calculated using the housekeeping control gene (GAPDH) quantification cycle (Cq) value and the gene of interest Cq value after averaging both technical replicates. The relative expression level of one gene was determined by 2^−ΔCq^, where ΔCq = Cq (gene of interest) - Cq (GAPDH). Relative expression level for the targeted gene was obtained upon dividing the targeted gene expression level of cells in experiments treated with the on-target CIRTS gRNA by those treated by the non-targeting (NT) CIRTS gRNA or other specified control. All qPCR primers can be found in **Supplementary Table 4**. All standard curve tests and efficiency comparisons for each primer pair can be found in **Supplementary Fig. 8**.

### Western blotting

48 hrs after transfection, media was removed from each well, and the cells were washed with ice cold phosphate-buffered saline and lysed in ice-cold RIPA buffer [50 mM Tris, 150 mM NaCl, 1% Triton X-100, 0.5% sodium deoxycholate, 0.1% sodium dodecyl sulfate (SDS), 1 mM ethylenediaminetetraacetic acid, pH 7.4] supplemented with protease inhibitors and phosphatase inhibitors (Cell Signaling, 5872S). After 10 min incubation at room temperature with rocking, lysates were centrifuged at 14,000 xg for 10 min at 4°C and the supernatant collected to remove cellular debris. Lysates were then frozen at −80 °C for later analysis.

Before gel loading, total protein concentration was measured by BCA assay (Thermo Scientific). The total protein amount loaded was confirmed to be within the linear range of detection for each antibody to detect each target protein for at least a 50% decrease in protein amount (**Supplementary Fig. 9**). 20 μg total protein was mixed with 4x protein loading buffer (50 mM Tris, pH 6.8, 2% SDS, 10% glycerol, 0.05% bromophenol blue, 100 mM DTT) and heated at 95°C for 5 min. Prepared lysates were loaded on a 12% SDS–PAGE gel and run at 100 V during stacking and then 150 V until the dye front reached the bottom of the gel.

The proteins were transferred onto a methanol-activated PVDF membrane (pore size 0.45 µm; Immobilon-P from Millipore) using a wet transfer system (Bio-Rad). After transfer, membranes were incubated with a 4% paraformaldehyde solution for 30 min to chemically fix α-synuclein to the membrane and reduce protein loss during blocking as has been previously reported for α-synuclein western blots^67^. Membranes were then cut at appropriate molecular weights to isolate α-synuclein (bottom) and α-tubulin (top) and each blocked with 3% bovine serum albumin (BSA) in TBST (200 mM Tris, 150 mM NaCl, 0.01% Tween 20, pH 7.5) buffer for 1 hr at room temperature. Membranes were next incubated with primary anti-α-synuclein antibody (Abcam; ab138501) or anti-α-tubulin-HRP antibody (Proteintech; HRP-66031) diluted 1:1000 or 1:5000 respectively in 3% BSA–TBST at 4°C overnight. Membranes were then washed with TBST buffer three times for 10 min each, followed by incubation with anti-rabbit-HRP secondary antibody (Abcam; ab6721) diluted 1:5000 in 3% BSA–TBST for blots detecting α-synuclein for 1 hr at room temperature. After secondary antibody incubation, membranes were again washed with TBST buffer three times for 10 min each before imaging. Membranes were imaged on a LI-COR Odyssey XF imager after incubation with SuperSignal West Pico PLUS chemiluminescent substrate (Thermo Scientific). Full western membrane images can be found in **Supplementary data**.

### Quantification of signal intensity on western blots

All image analysis was performed in EmpiriaStudio. The chemiluminescence channel image was processed such that the box area drawn over each band was equal and individually centered on the band(s) intensity being measured. The mean intensity is then divided by the corresponding loading control intensity. The given intensity ratio is then normalized to the ratio of the negative control (set at 1) for final quantification and reporting.

### Viral production and purification

For lentivirus production, HEK293T cells were plated on a 10-cm dish so that they would be ∼70% confluent 24 h later. The next day, media was replaced with 6 ml DMEM + 5% FBS, and cells were transfected with four plasmids: VSV-G envelope plasmid (Addgene, #12259), pRSV-Rev (Addgene, #12253), pMDLg/pRRE (Addgene, #12251), and pIND-α-syn + 3’ UTR vector in a 2:2:2:4 μg ratio using 3 μg acidified polyethylenimine. Three hours after transfection, media was replaced with DMEM + 10% FBS. At 24 h after transfection, virus-containing media was collected and replaced. At 48 h after transfection, virus-containing media was again collected and combined with the media taken previously. The virus-containing media was then centrifuged at 500 xg for 5 min, and the supernatant was filtered through a 0.45-μm PES filter to remove cellular debris. The virus was then concentrated with PEG-it Virus Precipitation Solution (System Biosciences, LV810A-1) following the manufacturer’s instructions, and viral titer was estimated via qPCR via Lentivirus Titer Kit (Applied Biological Materials, LV900). Virus was then used immediately or frozen at −80°C in single-use aliquots.

For AAV production, similarly HEK293T cells were plated on a 10-cm dish so that they would be ∼80% confluent 24 h later. The next day, cells were transfected with 5 μg pAdDeltaF6 helper plasmid (Addgene, #112867), 5 μg pAAV2/2 (Addgene, #232199), and 5 μg of AAV2-CIRTS plasmid or AAV2-GFP plasmid (where the GFP sequence replaces the CIRTS open reading frame) via 50 μL Lipofectamine 2000 reagent. Media was then exchanged daily until 72 h after transfection when the cells were washed with PBS, scraped from the plate, and centrifuged at 4°C for 10 min at 13,000 xg. The resulting cell pellet was resuspended in 500 μL PBS and lysed by repeated freeze/thaw cycles via alternating 30 min incubations in a −80°C freezer and 37°C water bath three times. The lysate was then centrifuged at 4°C for 10 min at 13,000 xg. The resulting virus-containing supernatant was then concentrated with PEG-it Virus Precipitation Solution following the manufacturer’s instructions. Virus was then frozen at −80°C in single-use aliquots. Viral transduction of SH-SY5Y cells was optimized by transducing cells with increasing volumes of AAV2-GFP virus and assessing transduction efficiency by GFP signal 48 h later by imaging with an inverted epifluorescence microscope (Leica DMi8) with a 10x objective, a Hamamatsu Orca-Flash 4.0 camera, and a 300 W Xenon light source (Sutter Lambda XL). Volumes that resulted in ∼100% viral transduction by AAV2-GFP were used for AAV2-CIRTS prepared in parallel for a given experiment.

### Lentiviral transduction and stable cell selection

SH-SY5Y were plated in a 6-well plate to be approximately 60% confluent 24 h later. pIND-α-syn + 3’ UTR-containing viral particles were then added to cells such that the multiplicity of infection (MOI) was approximately 0.3 in order to bias towards single-copy integration with one well receiving no virus. 48 h later media was replaced with fresh DMEM + 10% FBS + 300 μg/mL Geneticin™ Selective Antibiotic (Gibco) to select for stably integrated cells. Selections proceeded for two weeks with media exchange every ∼4 days until every cell in the well that received no virus had died and lifted from the bottom of the well. Surviving cells from the wells that received virus were passaged and pooled for outgrowth with fresh DMEM + 10% FBS + 100 μg/mL Geneticin™ to maintain the pIND-α-syn + 3’ UTR-containing SH-SY5Y population.

### AAV transduction and cell viability assay

Stable SHSY5Y^α-syn^ cells were plated in a white-walled 96-well plate (Corning) to be 50% confluent 24 h later. The next day, media in each cell was replaced with media + the indicated AAV2-CIRTS viral particle amount or an equivalent volume of PBS (vehicle). Cells were incubated with the AAV2-CIRTS viral particles for 48 h after which media was again replaced with media containing the indicated Dox amount. Cells were incubated with the indicated Dox dose for 72 h. After 72 h of Dox induction, media was exchanged with fresh media + 10 μL Cell Counting Kit 8 (WST-8 / CCK8; Abcam) solution and returned to the incubator for 2 h. After incubation with the WST-8 solution, the colorimetric output was measured by a Biotek Synergy plate reader set to read absorbance at 460 nm. After viability assay, RNA was isolated from the cells and prepared for qPCR analysis as earlier described.

### Statistics and reproducibility

All data are presented as mean ± SEM with individual data points. Statistical significance was assessed by unpaired two-tailed Student’s t-test, one-way analysis of variance (ANOVA), or two-way ANOVA with appropriate post hoc tests as described in the figure legends. P < .05 is considered statistically significant. Exact P-values are provided in **Supplementary data**. All experiments were performed three or more times independently under identical or similar conditions, except when indicated in the figure legends.

## Acknowledgements

This work was supported by The G. Harold and Leila Y. Mathers Charitable Foundation (FP106237, B.C.D.), the Dr. Ralph and Marian Falk Medical Research Trust, Bank of America, Private Bank, the National Institute of Biomedical Imaging and Bioengineering of the National Institutes of Health (R01-EB035016) and the National Science Foundation Graduate Research Fellowship (DGE-2022294368, R.W.S.). We thank Dr. Somayeh Ahmadiantehrani for editing assistance with the figures and manuscript. We also thank Dr. Tong Lan, Dr. Shubhashree Pani, Rachel Chan, Kanokpol Aphicho, Jelena Momirov, and the rest of the Dickinson lab for helpful discussions during this work. We thank Evan Wu and the University of Chicago CRI Bioinformatics Core for assistance analyzing the NGS data.

## Ethics declarations

B.C.D. and R.W.S. are inventors on patents related to the CIRTS technology. B.C.D. is a founder and holds equity in Tornado Bio, Inc.

## Data availability

All next-generation sequencing data generated in this study is available through the Sequence Read Archive under accession number: <u>PRJNA1559687</u>. All other data are reported in the **Source data**.

