## Supplementary material for "Human-based and nuclease-free programmable RNA knockdown with reduced transcriptome-wide toxicity": SI



**Supplementary Fig. 1: Extended GSEA data for Cas13d and shRNA NT gRNA RNA-seq vs. GFP**

**Supplementary Fig. 2: CIRTS-ZFP36 efficacy is greatest with cytoplasmic localization**

**Supplementary Fig. 3: hCtRNA CIRTS gRNA promoter testing**

**Supplementary Fig. 4: CIRTSv2 design generally improves mRNA degradation for additional CIRTS-degraders and outperforms dCas13d for cytosolic mRNA targeting**

**Supplementary Fig. 5: Extended data for RNA-seq of CIRTS-$ZFP36^{F126N}$ with NT gRNA vs. GFP**

**Supplementary Fig. 6: RNA-seq comparison between CIRTS, Cas13d, and shRNA for on-target *SNCA* mRNA degradation**

**Supplementary Fig. 7: CIRTSv2-$ZFP36^{F126N}$ can be applied to degrade additional mRNA and lncRNA**

**Supplementary Fig. 8: qPCR primer validation**

**Supplementary Fig. 9: HEK293T western blot linear detection range for α-synuclein**

**Supplementary Table 1: Representative plasmid sequences and maps**

**Supplementary Table 2: gRNA and spacer sequences**

**Supplementary Table 3: Amino acid sequences**

**Supplementary Table 4: Primer sequences**

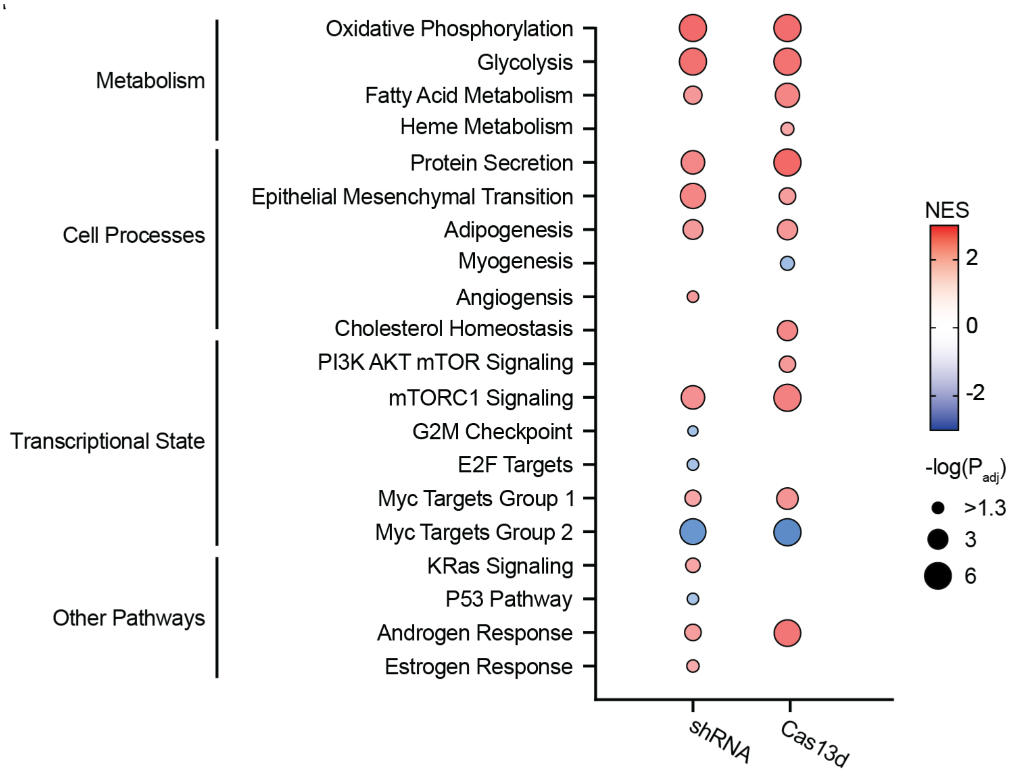



**Supplementary Fig. 1: Extended GSEA data for Cas13d and shRNA NT gRNA RNA-seq vs GFP**

Transcripts from NGS dataset meeting significance and fold-change cutoffs for both the Cas13d/gRNA-NT versus GFP/gRNA-NT and GFP/shRNA-NT versus GFP/gRNA-NT comparisons were analyzed via Hallmark MSigDB Gene Set Enrichment Analysis. All significantly enriched pathways not shown in **Fig. 1d** are shown here with both normalized enrichment score (NES) and adjusted p-value reported. All experiments were carried out in HEK293T cells. Full GSEA gene lists and statistics can be found in the **Source data file**.

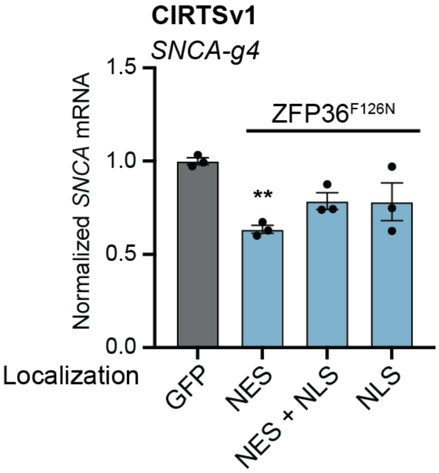


**Supplementary Fig. 2: CIRTS-ZFP36$^{F126N}$ efficacy is greatest with cytoplasmic localization**

Several CIRTS-ZFP36$^{F126N}$ constructs with either a nuclear export signal (NES), nuclear localization signal (NLS), or both (NES + NLS) are compared by their ability to degrade *SNCA* mRNA measured by qPCR when expressed alongside SNCA-g4. *SNCA* mRNA abundance is normalized to a CIRTS-GFP negative control with NES tag also expressed with SNCA-g4. All experiments were carried out in HEK293T cells with n = 3 biological replicates. All bar graph values are shown as mean ± SEM with data points. Statistical analysis was performed using one-way ANOVA with *post-hoc* Dunnett’s multiple comparisons test versus gRNA-matched CIRTS-GFP negative control. $**P < .01$. No asterisk = not significant. (see **Source Data** for calculations).

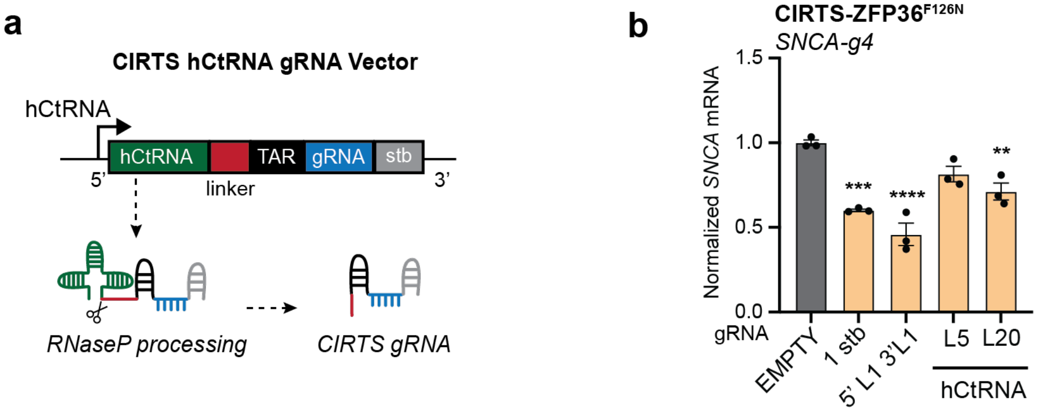


**Supplementary Fig. 3: hCtRNA CIRTS gRNA promoter testing**

**a,** Vector map detailing the hCtRNA CIRTS gRNA expression cassette which features a partial tRNA promoter which is cleaved from the gRNA by RNaseP after expression. **b**, Linear gRNA with hU6 or hCtRNA promoters with different linker lengths and circular gRNA containing the SNCA-g4 gRNA sequence are compared by their ability to facilitate CIRTS-ZFP36$^{F126N}$ to knockdown *SNCA* mRNA levels. *SNCA* mRNA abundance is normalized to cells transfected with a vector expressing CIRTS-ZFP36$^{F126N}$ and an empty gRNA expression cassette (i.e. hU6 promoter only). All experiments were carried out in HEK293T cells with n = 3 biological replicates. All bar graph values are shown as mean ± SEM with data points. Statistical analysis was performed using one-way ANOVA with *post-hoc* Dunnett’s multiple comparisons test versus degrader-matched gRNA negative control. $^{**}P < .01$, $^{***}P < .001$, $^{****}P < .0001$. No asterisk = not significant. (see **Source Data** for significance calculations).

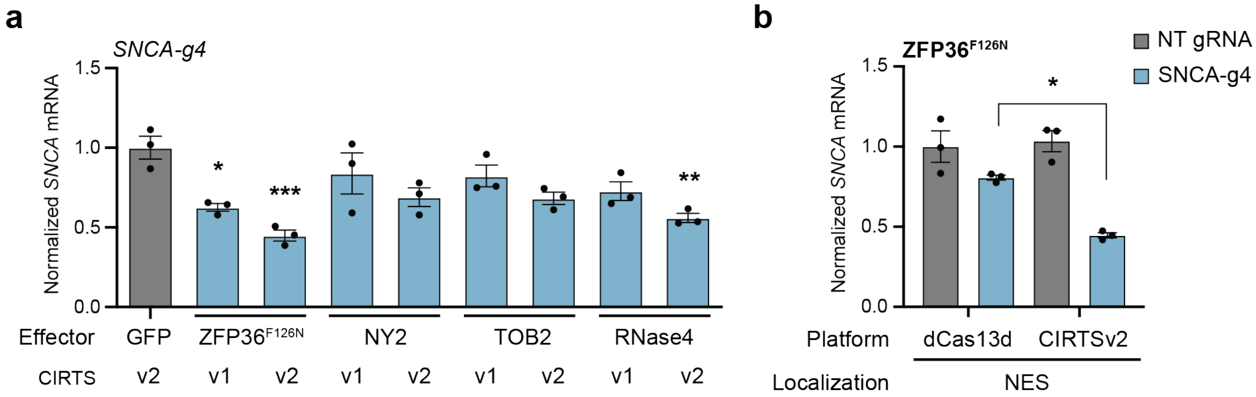


**Supplementary Fig. 4: CIRTSv2 design generally improves mRNA degradation by CIRTS-degraders and CIRTSv2-ZFP36$^{F126N}$ outperforms dCas13d-ZFP36$^{F126N}$**

**a**, CIRTS with β-defensin3 (v1) or CIRTS without β-defensin3 (v2) fused to several effectors are compared by their ability to knockdown *SNCA* mRNA levels when directed by the SNCA-g4 gRNA. *SNCA* mRNA abundance is normalized to cells transfected with CIRTS without β-defensin3 expressed alongside the SNCA-g4 gRNA. **b**, CIRTS and dCas13d are compared by their ability to degrade *SNCA* mRNA by directing the ZFP36$^{F126N}$ effector in conjunction with SNCA-g4. *SNCA* mRNA abundance is normalized to dCas13d with NT gRNA. All experiments were carried out in HEK293T cells with n = 3 biological replicates. All bar graph values are shown as mean ± SEM with data points. Statistical analyses were performed using one-way ANOVA with *post-hoc* Dunnett’s multiple comparisons test (a) versus gRNA-matched CIRTS-GFP negative control or (b) between gRNA-matched CIRTS and dCas13d ZFP36$^{F126N}$ fusions. $*P < .05$, $**P < .01$, $***P < .001$. No asterisk = not significant. (see **Source Data** for significance calculations).

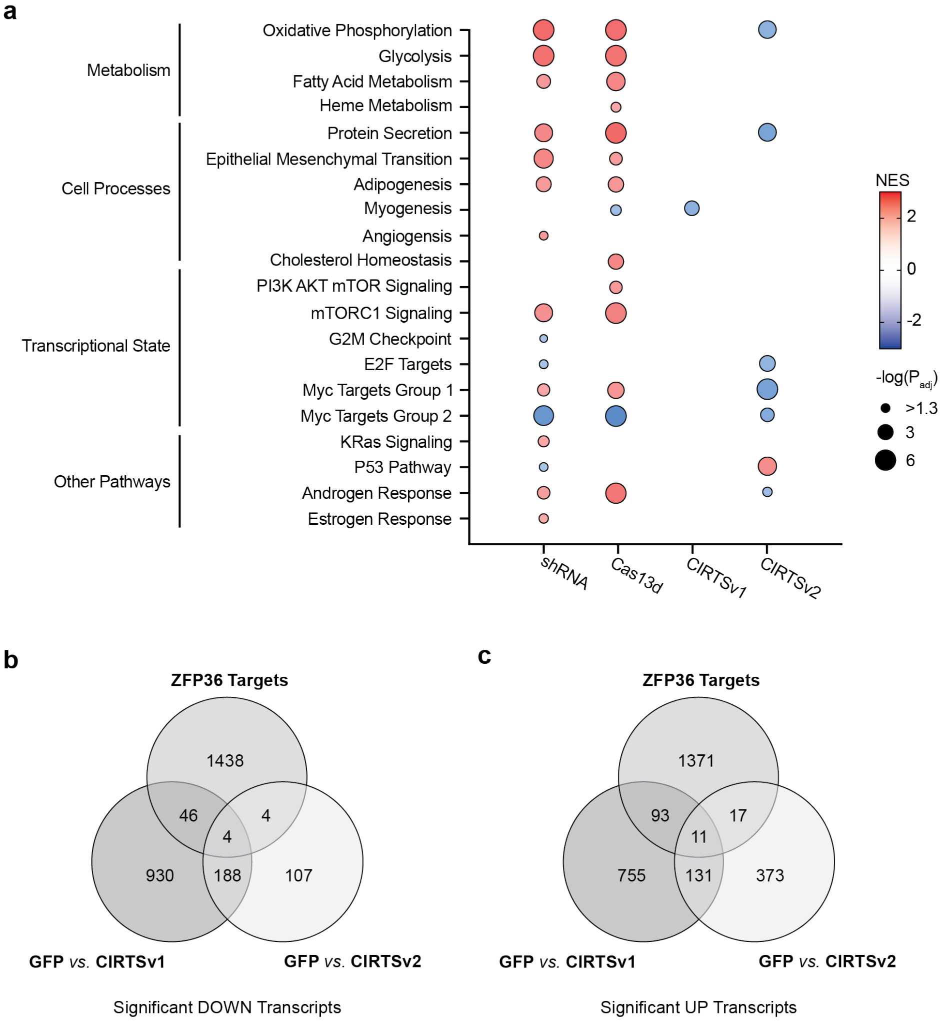


**Supplementary Fig. 5: Extended data for RNA-seq of CIRTS-$ZFP36^{F126N}$ with NT gRNA vs GFP**

**a,** Transcripts from NGS dataset meeting significance and fold-change cutoffs for all (Cas13d/gRNA-NT, GFP/shRNA-NT, CIRTSv1-$ZFP36^{F126N}$/gRNA-NT, and CIRTSv2-$ZFP36^{F126N}$/gRNA-NT) comparisons to GFP/gRNA-NT were analyzed via Hallmark MSigDB collection Gene Set Enrichment Analysis. All significantly enriched pathways not shown in **Fig. 1d** or **Fig. 4i** are shown here with both normalized enrichment score (NES) and adjusted p-value reported. **b**, 1,492 transcripts detected in both published ZFP36-bound mRNA profiling data and significantly downregulated in this study’s GFP/gRNA-NT vs. CIRTSv1-$ZFP36^{F126N}$/gRNA-NT and GFP vs. CIRTSv2-$ZFP36^{F126N}$/gRNA-NT RNA-seq experiments are grouped in a Venn diagram to show the number of transcripts shared between or unique to each dataset. **c**, The same published ZFP36-bound mRNA data set is compared with transcripts found to be significantly upregulated in this study’s GFP vs. CIRTSv1-$ZFP36^{F126N}$ and GFP vs. CIRTSv2-$ZFP36^{F126N}$ RNA-seq experiments. All experiments were carried out in HEK293T cells. Full GSEA gene lists and statistics as well as genes associated with (b) and (c) can be found in the **Source data file**.

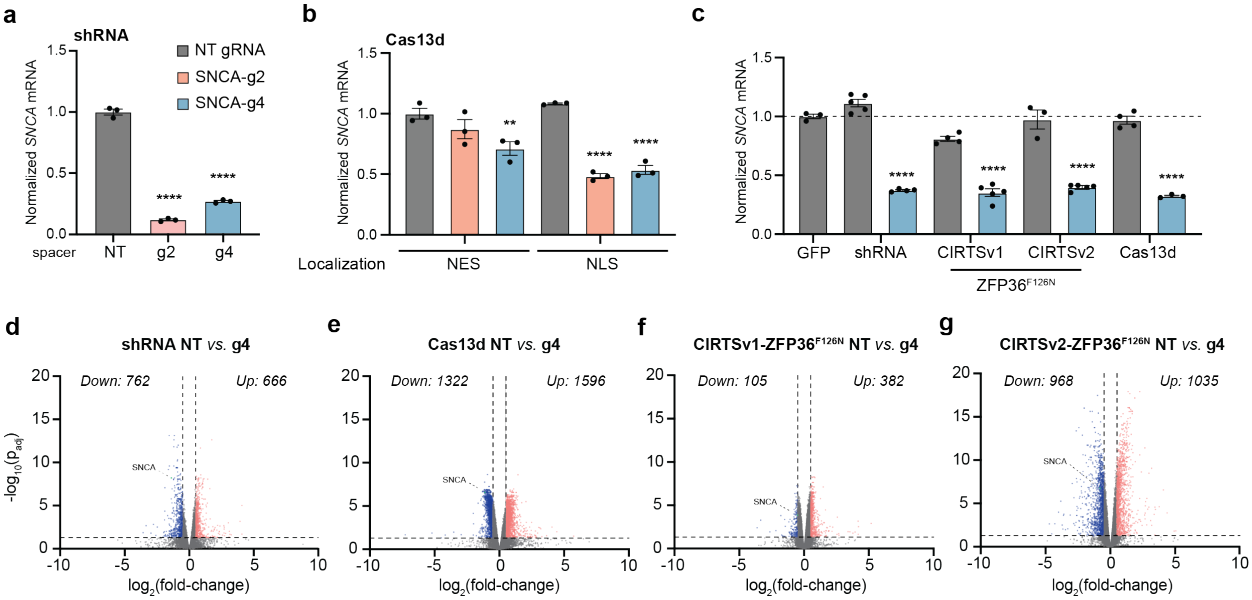


**Supplementary Fig. 6: RNA-seq comparison between CIRTS, Cas13d, and shRNA for on-target SNCA mRNA degradation**

**a,** shRNA with spacer sequences similar to either CDS SNCA-g2 or 3’ UTR SNCA-g4 are tested for their ability to knockdown *SNCA* mRNA expression by qPCR compared to a shRNA with NT spacer. **b,** Cas13d with either an NES or NLS localization tag targeting *SNCA* mRNA by expression alongside either CDS SNCA-g2 or 3’ UTR SNCA-g4. *SNCA* mRNA abundance is normalized to Cas13d with NES tag expressed with a NT gRNA. **c,** RNA inputs for RNA-seq experiments are analyzed for their *SNCA* mRNA levels by qPCR. *SNCA* mRNA abundance is normalized to cells transfected with GFP/gRNA-NT. **d-g**, Volcano plot analysis for 13,683 total transcripts detected in all conditions. *SNCA* transcript is marked in light green. In (**d**), 666 transcripts significantly enriched and 762 transcripts significantly deenriched in the cells transfected with GFP/shRNA-g4 compared to cells transfected with GFP/shRNA-NT. In (**e**), 1596 transcripts significantly enriched and 1322 transcripts significantly deenriched in cells transfected with Cas13d/gRNA-NT compared to Cas13d/SNCA-g4. In (**f**), 382 transcripts significantly enriched and 105 transcripts significantly deenriched in cells transfected with CIRTSv1-ZFP36$^{F126N}$/gRNA-NT compared to CIRTSv1-ZFP36$^{F126N}$/SNCA-g4. In (**g**), 1035 transcripts significantly enriched and 968 transcripts significantly deenriched in cells transfected with CIRTSv2-ZFP36$^{F126N}$/gRNA-NT compared to CIRTSv2-ZFP36$^{F126N}$/SNCA-g4. All experiments were carried out in HEK293T cells and are n = 3 or more biological replicates. All bar graph values are shown as mean ± SEM with data points. Statistical analyses were performed using one-way ANOVA with *post-hoc* Dunnett’s multiple comparisons test (a), (b), and (c) versus degrader-matched gRNA or spacer negative control. Cutoffs for RNA-seq volcano plots were $p_{adj} < 0.05$ and fold-change > 42%. $*P < .05$, $**P < .01$, $***P < .001$, $****P < .0001$. No asterisk = not significant. (see **Source Data** for significance calculations).

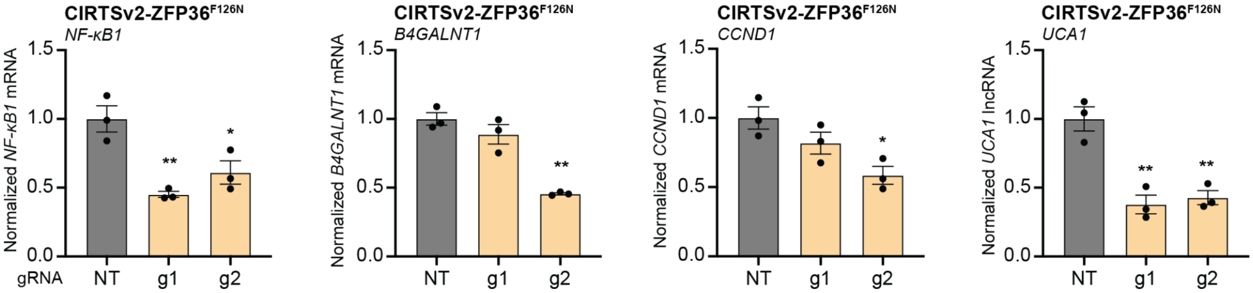


**Supplementary Fig. 7: CIRTSv2-ZFP36$^{F126N}$ can be applied to degrade additional mRNA and lncRNA**

gRNA targeting the 3’ UTR of several oncogenic mRNA and one lncRNA were designed and expressed alongside CIRTSv2-ZFP36$^{F126N}$. qPCR was carried out measure the levels of *NFκ-B1* mRNA, *B4GALNT1* mRNA, *CCND1* mRNA, or *UCA1* lncRNA after transfection with plasmid encoding target-matched gRNA-1 (g1) or gRNA-2 (g2) and CIRTSv2-ZFP36$^{F126N}$. Target expression levels were normalized to cells transfected with plasmid encoding CIRTSv2-ZFP36$^{F126N}$ and NT gRNA. Statistical analyses were performed using one-way ANOVA with *post-hoc* Dunnett’s multiple comparisons test versus CIRTSv2-ZFP36$^{F126N}$ expressed alongside NT gRNA. $*P < .05$, $**P < .01$. No asterisk = not significant. (see **Source Data** for significance calculations).

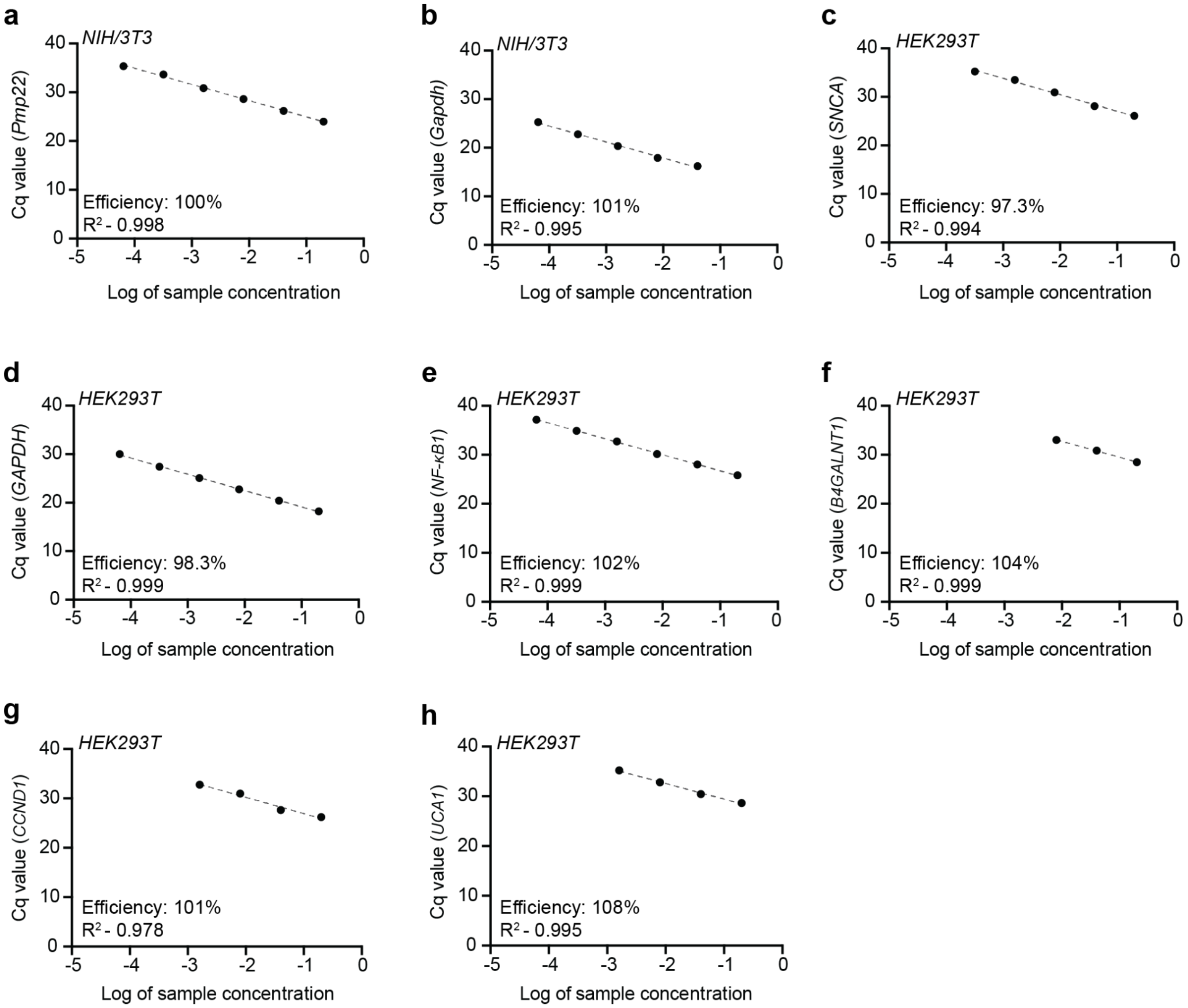


**Supplementary Fig. 8: qPCR primer validation**

Cq values with calculated amplification efficiency for primers specific to the noted RNA from a range of cDNA sample concentration reverse-transcribed from RNA isolated from the noted cell line. **a,** *Pmp22* qPCR with cDNA from NIH/3T3 cells. **b**, *Gapdh* qPCR with cDNA from NIH/3T3 cells. **c**, *SNCA* qPCR with cDNA from HEK293T cells. **d**, *GAPDH* qPCR with cDNA from HEK293T cells. **e**, *NFκ-B1* qPCR with cDNA from HEK293T cells. **f,** *B4GALNT1* qPCR with cDNA from HEK293T cells. **g**, *CCND1* qPCR with cDNA from HEK293T cells. **h**, *UCA1* qPCR with cDNA from HEK293T cells. Statistical analyses were performed using simple linear regression to obtain slope to calculate efficiency (formula can be found in the RT-qPCR section in **Methods**) and $R^2$ for the dashed line fit to the indicated data points.

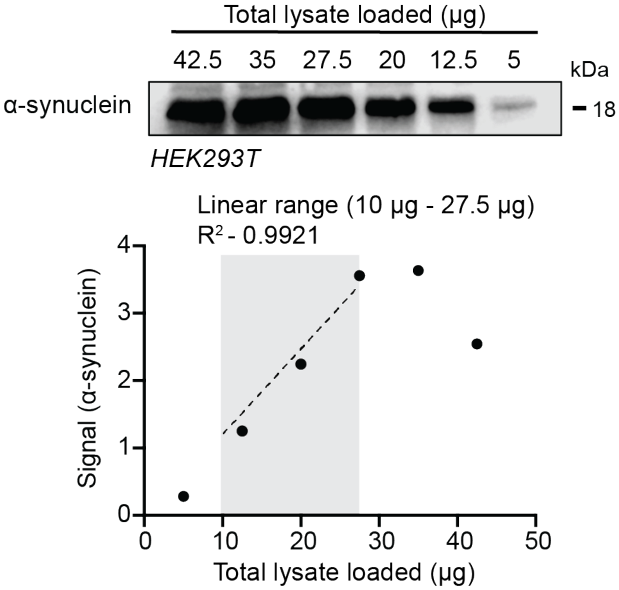


**Supplementary Fig. 9: HEK293T western blot linear detection range for α-synuclein**

Western blot for α-synuclein over a range of total HEK293T lysate loaded. Signal for each band is plotted below with the total lysate loaded range with the highest linearity shaded. Statistical analyses were performed using simple linear regression to obtain $R^2$ for the dashed line fit to the indicated data points.

**Supplementary Table 1**: Representative plasmids used in this study. Plasmids referenced in the main text not listed here are only different by the cloned gRNA sequence and are available upon request. All gRNA sequences used in this study can be found in Supplementary Table 2. Full DNA sequences for each plasmid listed here can also be found in the **Source data**.

| # | Description | Stock ID | Name | Plasmid Map |
|---|---|---|---|---|
| 1 | Cas13d (NLS)/NT-gRNA | 80-133 | Cas13d-gRNA: cmv NLS-Cas13d-NLS-FLAG; hU6-gRNA NT | https://benchling.com/s/seq-mQvn7XaCSZ2qenQttivh?item_id=seq_m8QUpkXopS&m=slm-skcXdvzbJbhcwJnI6G2Z |
| 2 | GFP/NT-gRNA | 83-122 | GFP-gRNA: cmv GFP-FLAG; hU6-gRNA NT | https://benchling.com/s/seq-3MTTmAmuG6u4oIrbYPM5?item_id=seq_4V8iPvbMex&m=slm-tEg3dre0S4y51VgrftFs |
| 3 | GFP/NT-shRNA | 83-123 | GFP-shRNA: cmv GFP-FLAG; hU6-shRNA NT | https://benchling.com/s/seq-Lc3JEQHYYUIBjo0CSsir?item_id=seq_PgdtSG6VPI&m=slm-ChNWL42TRtga8l3HLL3P |
| 4 | CIRTS-Pin/NT-gRNA | 59-06 | CIRTS-gRNA: cmv bdef-TBP6.7-NES-GGS-PIN-FLAG; hU6-1 TAR 1 stable NT gRNA | https://benchling.com/s/seq-2tUldzgJAUuAnhTOC1AN?item_id=seq_BvzpQ3S8Gm&m=slm-2ICJKaMRVYZf6cgnqcjQ |
| 5 | CIRTS-NY2/NT-gRNA | KJ892 | CIRTS-gRNA: cmv bdef-TBP6.7-NES-GGS-NY2-FLAG; hU6-1 TAR 1 stable NT gRNA | https://benchling.com/s/seq-FipYsVKv58jrEP5gSKjy?item_id=seq_RKsUZSZLlY&m=slm-zG9MluAq0x45RBwQ6IZQ |
| 6 | CIRTS-CNOT7/NT-gRNA | 59-57 | CIRTS-gRNA: cmv bdef-TBP6.7-NES-GGS-CNOT7-FLAG; hU6-1 TAR | https://benchling.com/s/seq-H3LEHgH3Vy1Wo |

| | | | | |
|---|---|---|---|---|
| | | | 1 stable NT gRNA | d7v1Ihr?item_id=seq_MG5QgZWgeD&m=slm-eo3VFaLgLnm8BlOSZBMy |
| 7 | CIRTS-TOB2/NT-gRNA | 58-41 | CIRTS-gRNA: cmv bdef-TBP6.7-NES-GGS-TOB2-FLAG; hU6-1 TAR 1 stable NT gRNA | https://benchling.com/s/seq-LASM0KyGX2Fr9GyfGOtI?item_id=seq_KA4VJWEMyR&m=slm-oH8RjWoJuhF4t0877XhQ |
| 8 | CIRTS-ZFP36/NT-gRNA | 58-77 | CIRTS-gRNA: cmv bdef-TBP6.7-NES-GGS-ZFP36-FLAG; hU6-1 TAR 1 stable NT gRNA | https://benchling.com/s/seq-22r2GZoiAoisc4fhigyE?item_id=seq_2F975D2Zpd&m=slm-dmSvWm1haztFSSUCjmHY |
| 9 | CIRTS-NANOS3/NT-gRNA | 58-79 | gRNA-CIRTS CMV-bdef-TBP-NANOS3_hU6-gRNA:NT | https://benchling.com/s/seq-qAihjt9oLqc3sLD5JNLT?item_id=seq_VG3sbwUJ89&m=slm-EgxapQ9JD7qaXZwhHknQ |
| 10 | CIRTS-RNaseL(deltaN335)/NT-gRNA | 59-63 | CIRTS-gRNA: cmv bdef-TBP6.7-NES-GGS-RNaseL(deltaN335)-FLAG; hU6-1 TAR 1 stable NT gRNA | https://benchling.com/s/seq-QGf6wk4MOcJ20xdoxbzd?item_id=seq_VpyfEO60L8&m=slm-Vo4Lmr10LBSnitpDzkVG |
| 11 | CIRTS-RNase4/NT-gRNA | 65-29 | CIRTS-gRNA: cmv bdef-TBP6.7-NES-GGS-RNase4-FLAG; hU6-1 TAR 1 stable NT gRNA | https://benchling.com/s/seq-iOCE5umCdSeDFE2cxUmL?item_id=seq_Cuiu4jRwBv&m=slm-CltYpx3IyWHoTbIYhj1Y |
| 12 | CIRTS-RNase1/NT-gRNA | 59-31 | CIRTS-gRNA: cmv bdef-TBP6.7-NES-GGS-RNase1-FLAG; hU6-1 TAR 1 stable NT gRNA | https://benchling.com/s/seq-DQoSbsKUhM2c5ylbsFOJ?item_id= |

| | | | | |
|---|---|---|---|---|
| | | | | seq_esYeTmjNoF&m=slm-pjFkXFD8HFwiFHnwfNj6 |
| 13 | CIRTS-HRSP12/NT-gRNA | 59-65 | CIRTS-gRNA: cmv bdef-TBP6.7-NES-GGS-HRSP12-FLAG; hU6-1 TAR 1 stable NT gRNA | https://benchling.com/s/seq-U81qdZDXBrfMJpW4PaMN?item_id=seq_UMSkh30y3T&m=slm-weOdGoYthW5OSU09BFuX |
| 14 | CIRTS-RPP25/NT-gRNA | 65-30 | CIRTS-gRNA: cmv bdef-TBP6.7-NES-GGS-RPP25-FLAG; hU6-1 TAR 1 stable NT gRNA | https://benchling.com/s/seq-LioodoNH2N6BJJsR9pJF?item_id=seq_K2IwO6PezK&m=slm-gLntQ2bvTp7aJrupFja4 |
| 15 | CIRTS-SNRPA/NT-gRNA | 59-61 | CIRTS-gRNA: cmv bdef-TBP6.7-NES-GGS-SNRPA-FLAG; hU6-1 TAR 1 stable NT gRNA | https://benchling.com/s/seq-qKFItBrgMjfrRl7mlXB4?item_id=seq_oOW34AGaku&m=slm-8imCZ57QsK81IEJ0oKOn |
| 16 | CIRTS-GFP/PMP22-g1 5’ UTR | 67-185 | CIRTS-gRNA: cmv bdef-TBP6.7-NES-GGS-GFP-FLAG; hU6-1 TAR 1 stable mPMP22 g1 5' UTR | https://benchling.com/s/seq-GNSWLzEPI7pSSHSrvpDI?item_id=seq_whrJCxnoD8&m=slm-CHuEEkeWUMDpcxILimjh |
| 17 | CIRTS-ZFP36(CTD)/SNCA-g4 1 TAR 1 stb | 77-168 | CIRTS-gRNA: cmv bdef-TBP6.7-NES-GGS-ZFP36 CTD-FLAG; hU6-1 TAR 1 stable SNCA-g4 gRNA | https://benchling.com/s/seq-7wBs2yQKvVSLpu0u87Nb?item_id=seq_u2TV2Vmkkf&m=slm-hQKHmHsStF58r5gtwAMF |
| 18 | ZFP36(NTD)-CIRTS-ZFP36(CTD)/SNCA-g4 1 TAR 1 stb | 78-13 | CIRTS-gRNA: cmv ZFP36 NTD-bdef-TBP6.7-NES-GGS-ZFP36 CTD-FLAG; hU6-1 TAR 1 stable SNCA-g4 gRNA | https://benchling.com/s/seq-gqqD0PNpcOnsnOJxkujQ?item_id=seq_2SxyxqDWp |

| | | | | |
|---|---|---|---|---|
| | | | | X&m=slm-wDB6NXP4zMWDBpG7t2CV |
| 19 | CIRTS-ZFP36$^{F126N}$/EMPTY | 79-177 | CIRTS-gRNA: cmv bdef-TBP6.7-NES-GGS-ZFP36 (F126N)-FLAG; hU6-EMPTY | https://benchling.com/s/seq-28ScS0FsAdBZVlLfKpwE?item_id=seq_YujLcmTEfC&m=slm-PC0xLZkNpWMTFO8w1Qd5 |
| 20 | CIRTS-ZFP36$^{F126N}$/SNCA-g4 1 TAR | 79-186 | CIRTS-gRNA: cmv bdef-TBP6.7-NES-GGS-ZFP36 (F126N)-FLAG; hU6-1 TAR SNCA-g4 gRNA | https://benchling.com/s/seq-QaaVdTwexIJctTdkQO5f?item_id=seq_VPrXHlDDOV&m=slm-NSgRxgt17Gmp17sVamZT |
| 21 | CIRTS-ZFP36$^{F126N}$/SNCA-g4 1 TAR 1 stb | 76-133 | CIRTS-gRNA: cmv bdef-TBP6.7-NES-GGS-ZFP36 (F126N)-FLAG; hU6-1 TAR 1 stable SNCA-g4 gRNA | https://benchling.com/s/seq-WUwXya2O4lN159TfOEMa?item_id=seq_2uhPdU6xkH&m=slm-SakZHArgLnkQRda4pyVx |
| 22 | CIRTS-ZFP36$^{F126N}$/SNCA-g4 tornado 5’L0 3’L1 | 78-49 | CIRTS-gRNA: cmv bdef-TBP6.7-NES-GGS-ZFP36 (F126N)-FLAG; hU6-Tornado 1 TAR SNCA-g4 (5'L0 3'L1) | https://benchling.com/s/seq-6De4lUkRZP5AxKj92zvT?item_id=seq_VymPGtbBby&m=slm-8tFtI5yKBrkoCq86m4Qx |
| 23 | CIRTS-ZFP36$^{F126N}$/SNCA-g4 tornado 5’L1 3’L1 | 78-51 | CIRTS-gRNA: cmv bdef-TBP6.7-NES-GGS-ZFP36 (F126N)-FLAG; hU6-Tornado 1 TAR SNCA-g4 (5'L1 3'L1) | https://benchling.com/s/seq-IltG6mrcDLTsPHaBtWbZ?item_id=seq_8HXCvbCuum&m=slm-vDvpAcxziet9hCtxse2Z |
| 24 | CIRTS-ZFP36$^{F126N}$/SNCA-g4 tornado 5’L1 3’L2 | 79-22 | CIRTS-gRNA: cmv bdef-TBP6.7-NES-GGS-ZFP36 (F126N)-FLAG; hU6-Tornado 1 TAR SNCA-g4 (5'L1 3'L2) | https://benchling.com/s/seq-zLteMHD1aRno8Kp8hLmq?item_id=seq_UJJEa4l6dd&m=slm- |

| | | | | |
|---|---|---|---|---|
| | | | | q1RZ10k12pHX23O95otQ |
| 25 | CIRTS-ZFP36$^{F126N}$/SNCA-g4 tornado 5’L2 3’L2 | 79-21 | CIRTS-gRNA: cmv bdef-TBP6.7-NES-GGS-ZFP36 (F126N)-FLAG; hU6-Tornado 1 TAR SNCA-g4 (5'L2 3'L2) | https://benchling.com/s/seq-78WPYRsVZSAjhJ79z3pq?item_id=seq_9Tkj3i4Wwg&m=slm-l9hkPO6ezRHc6bSMZHhe |
| 26 | CIRTS-ZFP36$^{F126N}$/SNCA-g4 tornado 5’L1 3’L3 | 79-24 | CIRTS-gRNA: cmv bdef-TBP6.7-NES-GGS-ZFP36 (F126N)-FLAG; hU6-Tornado 1 TAR SNCA-g4 (5'L1 3'L3) | https://benchling.com/s/seq-OJSzLSH5HP1Ny817MsQD?item_id=seq_FRHHgZyRy1&m=slm-BEuISykZDqWZHX5Qgqt1 |
| 27 | CIRTS-ZFP36$^{F126N}$/SNCA-g4 hCtRNA L5 | 78-53 | CIRTS-gRNA: cmv bdef-TBP6.7-NES-GGS-ZFP36 (F126N)-FLAG; hCtRNA-1 TAR 1 stable SNCA-g4 | https://benchling.com/s/seq-sW792ABcPLi1ASWrwhBB?item_id=seq_GzARnwF0Ya&m=slm-n2ndNr3RIexs3gZI9ehI |
| 28 | CIRTS-ZFP36$^{F126N}$/SNCA-g4 hCtRNA L20 | 78-54 | CIRTS-gRNA: cmv bdef-TBP6.7-NES-GGS-ZFP36 (F126N)-FLAG; hCtRNA-L20 1 TAR 1 stable SNCA-g4 | https://benchling.com/s/seq-KoH3IQjKrmETdlMdkgpQ?item_id=seq_OVmQO4oF27&m=slm-mFdYohMHQL6XvlpNhx1S |
| 29 | CIRTSv2-GFP/SNCA-g4 5’L1 3’L1 | 79-185 | CIRTSv2-gRNA: cmv TBP6.7-NES-GGS-GFP-FLAG; hU6-Tornado 1 TAR SNCA-g4 (5'L1 3'L2) | https://benchling.com/s/seq-UEYDxg4lAwZNVmaEkdXX?item_id=seq_SUQBPAA4rz&m=slm-DfOSqj9Sz6SwsWmkgIHg |
| 30 | CIRTSv2-ZFP36$^{F126N}$/SNCA-g4 tornado 5’L1 3’2 | 79-194 | CIRTSv2-gRNA: cmv TBP6.7-NES-GGS-ZFP36 (F126N)-FLAG; hU6-Tornado 1 TAR SNCA-g4 (5'L1 3'L2) | https://benchling.com/s/seq-fak3NZ7aggHe0w7QZhUF?item_id=seq_izNywBQJq0&m=slm-YOKz5DBfsQCza |

| | | | | |
|---|---|---|---|---|
| | | | | bysaADB |
| 31 | dCas13d-ZFP36$^{F126N}$/SNCA-g4 | 80-135 | dCas13d-gRNA: cmv dCas13d-NES-GGS-ZFP36 (F126N)-FLAG; hU6-gRNA hSNCA g4 3' UTR | https://benchling.com/s/seq-COjAqGIxBWygbUcNSG26?item_id=seq_xlEA34ivFk&m=slm-LjmJrE29BhXOj5vFJJGL |
| 32 | Cas13d (NES)/SNCA-g4 | 80-130 | Cas13d-gRNA: cmv Cas13d-NES-FLAG; hU6-gRNA hSNCA g4 3' UTR | https://benchling.com/s/seq-NH6cOsZAPHE2woyH9sdN?item_id=seq_ZqnbCzv82F&m=slm-wqEWFzO5FZw3wyQu7ihf |
| 33 | pINDUCER20-α-Syn (+ 3' UTR isoform 3) | 80-52 | pINDUCER20-α-Syn (+ 3' UTR isoform 3) [TRE2-miniCMV-asyn-3' UTR iso3; UbC-rtTA3-IRES-NeoR] | https://benchling.com/s/seq-oLdeLqgRF0g10PKxxZM3?item_id=seq_QHT8So94ht&m=slm-iD8PaBMYySFxGETXwrH7 |
| 34 | AAV2-GFP | 72-151 | pX601-AAV-EF1a-GFP-hU6::hp-NT-t1-st | https://benchling.com/s/seq-VDIqmJxDQQbXkyKRNjEf?item_id=seq_8zSDENPXrW&m=slm-bVyNk4SQ9WWIpRX2fdzH |
| 35 | AAV2-CIRTS | 83-111 | pX601-AAV-eF1a full::TBP6.7-NES-GGS-ZFP36 (F126N)-FLAG; hU6-1 TAR 5L1 3L2 tornado gRNA hSNCA g4 | https://benchling.com/s/seq-zFWOJixVgrkeKJteQH9M?item_id=seq_pYnKZG7u8q&m=slm-zDPPKAcSpre0FKRQUiz0 |

**Supplementary Table 2**: gRNA and spacer sequences used in this study.

| # | Type: | Target-Number: | Sequence (5’ to 3’): |
|---|---|---|---|
| 1 | Cas13d | NT | ugacagcccacauggcauuccac |

| | | | |
|---|---|---|---|
| 2 | shRNA | NT | ugacagcccacauggcauu |
| 3 | CIRTS | NT | ugacagcccacauggcauuccacuuaucacuggcauccuu |
| 4 | CIRTS | PMP22-g1 5’ UTR | gguggcugggaguugggcucgggaucagaggagcggugcc |
| 5 | CIRTS | PMP22-g2 CDS | cgaugugcaggaacaggauccccaacaagaguaggagcau |
| 6 | CIRTS | PMP22-g3 CDS | gagacgaagagcaacacuagcaccgcgaugugcaggaaca |
| 7 | CIRTS | PMP22-g4 CDS | ucagucguguguccauugcccacgagccauuggcugacga |
| 8 | CIRTS | PMP22-g5 CDS | agacugcagccauucgcucacugaugaggaguagcagugu |
| 9 | CIRTS | PMP22-g6 CDS | cugaagaugacagacaggaucaugguggccuggacagacu |
| 10 | CIRTS | PMP22-g7 CDS | cagaagaacaggaacagagccaggacgcugaagaugacag |
| 11 | CIRTS | PMP22-g8 CDS | aauccagugauguaaaaccggccgccuuuggugagaguga |
| 12 | CIRTS | PMP22-g9 CDS | augccacucacugugccucacuguguagauggccgcugca |
| 13 | CIRTS | PMP22-g10 CDS | gcgaagccauaggaguagucaguguugacaugccacucac |
| 14 | CIRTS | PMP22-g11 CDS | aucacauagaugauaccacugaggagggcuaggggaaagg |
| 15 | CIRTS | PMP22-g12 3’ UTR | cuaugcgcgcucagagccuagacggacggugcgucgucgg |
| 16 | CIRTS | PMP22-g13 3’ UTR | guugguuuuguucucugguuuccuuccucccucccugugg |
| 17 | CIRTS | PMP22-g14 3’ UTR | gauauuauauacaucuucaaucaacagcaauccccacuca |
| 18 | CIRTS | PMP22-g15 3’ UTR | caaaacaaagauacugagcuugguuauaguguuaggaugu |
| 19 | CIRTS | PMP22-g16 3’ UTR | ugcacugggucacccauaguguaaaggucuucaacugucu |
| 20 | CIRTS | PMP22-g17 3’ UTR | cuugucucugacuucucauuuaaacguguggccccaguac |
| 21 | CIRTS | PMP22-g18 3’ UTR | gauuuauuuauuguaguaauaacaacagccuagcuaggua |
| 22 | CIRTS | PMP22-g19 3’ UTR | uugguggccaauacaagucaucgccagacaguccuuggag |
| 23 | CIRTS | PMP22-g20 3’ UTR | caguugguauaaaaucagagaaagcaagcaaaaacaagaa |
| 24 | CIRTS | SNCA-g1 CDS | ucuucucagccacuguugccacaccaugcaccacucccuc |
| 25 | CIRTS | SNCA-g2 CDS | agaaggcauuucauaagccucauugucaggauccacaggc |
| 26 | CIRTS | SNCA-g3 3’ UTR | cugucagcagaucucaagaaacugggagcaaagauauuuc |
| 27 | CIRTS | SNCA-g4 3’ UTR | acaucguagauugaagccacaaaauccacagcacacaaag |
| 28 | CIRTS | SNCA-g5 3’ UTR | aauucucaccauuuauauacaaacacaagugaauaaaaca |
| 29 | CIRTS | SNCA-g6 3’ UTR | acuuucaauaauuaaucacagccacuuaaggaaccagugc |

| | | | |
|---|---|---|---|
| 30 | CIRTS | SNCA-g7 3’ UTR | cgaauauuauuuauugucagaaagguacagcauucacacc |
| 31 | CIRTS | SNCA-g8 3’ UTR | gggagugaauaugagacaagcuuccugaaaaggcuuauau |
| 32 | shRNA | SNCA-g4 3’ UTR | ugaagccacaaaauccaca |
| 33 | Cas13d | SNCA-g4 3’ UTR | auugaagccacaaaauccacagc |
| 34 | Cas13d | SNCA-g2 CDS | aaggcauuucauaagccucauug |
| 35 | CIRTS | NFKB1-g1 3’ UTR | caaaaugaugcuguggucagaaggaaugccagguggcgac |
| 36 | CIRTS | NFKB1-g2 3’ UTR | ccuuuaaaguauuugaucuaaaaaacauauuuacaauagc |
| 37 | CIRTS | B4GALNT1-g1 3’ UTR | cuucgcaccgcagcgcagcgcggcucagcucccggcucgu |
| 38 | CIRTS | B4GALNT1-g2 3’ UTR | acuggggaacuugaacaauggacaucuacaaggagacugg |
| 39 | CIRTS | CCND1-g1 3’ UTR | aggaaggggcaggggauaagaauucaucggaaccgaacuu |
| 40 | CIRTS | CCND1-g2 3’ UTR | cuggaagucaacgguagcagcgcaauaagaaaauggagcu |
| 41 | CIRTS | UCA1-g1 3’ UTR | ccuuuggguugagguuccugucacgcguguccguauagaa |
| 42 | CIRTS | UCA1-g2 3’ UTR | caagucauaaugguggaaugucguaagguggguuaauuag |

**Supplementary Table 3**: Amino acid sequences

| # | Name | Amino acid sequence |
|---|---|---|
| 1 | NLS-Cas13d-NLS | MPKKKRKVGVKSTLVSGSKVYMTTFAEGSDARLEKIVEGDSIRSVNEG<br>EAFSAEMADKNAGYKIGNAKFSHPKGYAVVANNPLYTGPVQQDMLGL<br>KETLEKRYFGESADGNDNICIQVIHNILDIEKILAEYITNAAYAVNNISGLD<br>KDIIGFGKFSTVYTYDEFKDPEHHRAAFNNNDKLINAIKAQYDEFDNFL<br>DNPRLGYFGQAFFSKEGRNYIINYGNECYDILALLSGLRHWVVHNNEE<br>ESRISRTWLYNLDKNLDNEYISTLNYLYDRITNELTNSFSKNSAANVNYI<br>AETLGINPAEFAEQYFRFSIMKEQKNLGFNITKLREVMLDRKDMSEIRK<br>NHKVFDSIRTKVYTMMDFVIYRYYIEEDAKVAAANKSLPDNEKSLSEKD<br>IFVINLRGSFNDDQKDALYYDEANRIWRKLENIMHNIKEFRGNKTREYK<br>KKDAPRLPRILPAGRDVSAFSKLMYALTMFLDGKEINDLLTTLINKFDNI<br>QSFLKVMPLIGVNAKFVEEYAFFKDSAKIADELRLIKSFARMGEPIADAR<br>RAMYIDAIRILGTNLSYDELKALADTFSLDENGNKLKKGKHGMRNFIINN<br>VISNKRFHYLIRYGDPAHLHEIAKNEAVVKFVLGRIADIQKKQGQNGKN<br>QIDRYYETCIGKDKGKSVSEKVDALTKIITGMNYDQFDKKRSVIEDTGR<br>ENAEREKFKKIISLYLTVIYHILKNIVNINARYVIGFHCVERDAQLYKEKG<br>YDINLKKLEEKGFSSVTKLCAGIDETAPDKRKDVEKEMAERAKESIDSL<br>ESANPKLYANYIKYSDEKKAEEFTRQINREKAKTALNAYLRNTKWNVII<br>REDLLRIDNKTCTLFRNKAVHLEVARYVHAYINDIAEVNSYFQLYHYIM<br>QRIIMNERYEKSSGKVSEYFDAVNDEKKYNDRLLKLLCVPFGYCIPRFK<br>NLSIEALFDRNEAAKFDKEKKKVSGNS |
| 2 | CIRTS-GFP | MGIINTLQKYYCRVRGGRCAVLSCLPKEEQIGKCSTRGRKCCRRKKG<br>GSGGSGGSGGSGGSGGSMAVPETRPNHTIYINNLNSKIKKDELKKSL |

| | | |
|---|---|---|
| | | YAIFSQFGQILDILVPRQRTPRGQAFVIFKEVSSATNALRSMQGFPFYD<br>KPMRIQYAKTDKRIPAKMKGTFVGSLQLPPLERLTLGGSGGSGGSGG<br>SGGSGGSVSKGEELFTGVVPILVELDGDVNGHKFSVSGEGEGDATYG<br>KLTLKFICTTGKLPVPWPTLVTTLTYGVQCFSRYPDHMKQHDFFKSAM<br>PEGYVQERTIFFKDDGNYKTRAEVKFEGDTLVNRIELKGIDFKEDGNIL<br>GHKLEYNYNSHNVYIMADKQKNGIKVNFKIRHNIEDGSVQLADHYQQN<br>TPIGDGPVLLPDNHYLSTQSALSKDPNEKRDHMVLLEFVTAAGITLGM<br>DELYK |
| 3 | CIRTSv1 (β-defensin3-GGS-TBP6.7-NES-GGS) | MGIINTLQKYYCRVRGGRCAVLSCLPKEEQIGKCSTRGRKCCRRKKG<br>GSGGSGGSGGSGGSGGSMAVPETRPNHTIYINNLNSKIKKDELKKSL<br>YAIFSQFGQILDILVPRQRTPRGQAFVIFKEVSSATNALRSMQGFPFYD<br>KPMRIQYAKTDKRIPAKMKGTFVGSLQLPPLERLTLGGSGGSGGSGG<br>SGGSGGS |
| 4 | CIRTS-Pin nuclease | MGIINTLQKYYCRVRGGRCAVLSCLPKEEQIGKCSTRGRKCCRRKKG<br>GSGGSGGSGGSGGSGGSMAVPETRPNHTIYINNLNSKIKKDELKKSL<br>YAIFSQFGQILDILVPRQRTPRGQAFVIFKEVSSATNALRSMQGFPFYD<br>KPMRIQYAKTDKRIPAKMKGTFVGSLQLPPLERLTLGGSGGSGGSGG<br>SGGSGGSMELEIRPLFLVPDTNGFIDHLASLARLLESRKYILVVPLIVINE<br>LDGLAKGQETDHRAGGYARVVQEKARKSIEFLEQRFESRDSCLRALT<br>SRGNELESIAFRSEDITGQLGNNDDLILSCCLHYCKDKAKDFMPASKE<br>EPIRLLREVVLLTDDRNLRVKALTRNVPVRDIPAFLTWAQVG |
| 5 | CIRTS-NY2 | MGIINTLQKYYCRVRGGRCAVLSCLPKEEQIGKCSTRGRKCCRRKKG<br>GSGGSGGSGGSGGSGGSMAVPETRPNHTIYINNLNSKIKKDELKKSL<br>YAIFSQFGQILDILVPRQRTPRGQAFVIFKEVSSATNALRSMQGFPFYD<br>KPMRIQYAKTDKRIPAKMKGTFVGSLQLPPLERLTLGGSGGSGGSGG<br>SGGSGGSMSASSLLEQRPKGQGNKVQNGSVHQKDGLNDDDFEPYL<br>SPQARPNNAYTAMSDSYLPSYYSPSIGFSYSLGEAAWSTGGDTAMPY<br>LTSYGQLSNGEPHFLPDAMFGQPGALGSTPFLGQHGFNFFPSGIDFS<br>AWGNNSSQGQSTQSSGYSSNYAYAPSSLGGAMIDGQSAFANETLNK<br>APGMNTIDQGMAA |
| 6 | CIRTS-CNOT7 | MGIINTLQKYYCRVRGGRCAVLSCLPKEEQIGKCSTRGRKCCRRKKG<br>GSGGSGGSGGSGGSGGSMAVPETRPNHTIYINNLNSKIKKDELKKSL<br>YAIFSQFGQILDILVPRQRTPRGQAFVIFKEVSSATNALRSMQGFPFYD<br>KPMRIQYAKTDKRIPAKMKGTFVGSLQLPPLERLTLGGSGGSGGSGG<br>SGGSGGSMPAATVDHSQRICEVWACNLDEEMKKIRQVIRKYNYVAMD<br>TEFPGVVARPIGEFRSNADYQYQLLRCNVDLLKIIQLGLTFMNEQGEYP<br>PGTSTWQFNFKFNLTEDMYAQDSIELLTTSGIQFKKHEEEGIETQYFAE<br>LLMTSGVVLCEGVKWLSFHSGYDFGYLIKILTNSNLPEEELDFFEILRLF<br>FPVIYDVKYLMKSCKNLKGGLQEVAEQLELERIGPQHQAGSDSLLTGM<br>AFFKMREMFFEDHIDDAKYCGHLYGLGSGSSYVQNGTGNAYEEEANK<br>QS |
| 7 | CIRTS-TOB2 | MGIINTLQKYYCRVRGGRCAVLSCLPKEEQIGKCSTRGRKCCRRKKG<br>GSGGSGGSGGSGGSGGSMAVPETRPNHTIYINNLNSKIKKDELKKSL<br>YAIFSQFGQILDILVPRQRTPRGQAFVIFKEVSSATNALRSMQGFPFYD<br>KPMRIQYAKTDKRIPAKMKGTFVGSLQLPPLERLTLGGSGGSGGSGG<br>SGGSGGSMQLEIKVALNFIISYLYNKLPRRRADLFGEELERLLKKKYEG<br>HWYPEKPLKGSGFRCVHIGEMVDPVVELAAKRSGLAVEDVRANVPEE<br>LSVWIDPFEVSYQIGEKGAVKVLYLDDSEGCGAPELDKEIKSSFNPDA<br>QVFVPIGSQDSSLSNSPSPSFGQSPSPTFIPRSAQPITFTTASFAATKF<br>GSTKMKKGGGAASGGGVASSGAGGQQPPQQPRMARSPTNSLLKHK |

| | | |
|---|---|---|
| | | SLSLSMHSLNFITANPAPQSQLSPNAKEFVYNGGGSPSLFFDAADGQ<br>GSGTPGPFGGSGAGTCNSSSFDMAQVFGGGANSLFLEKTPFVEGLS<br>YNLNTMQYPSQQFQPVVLAN |
| 8 | CIRTS-ZFP36 | MGIINTLQKYYCRVRGGRCAVLSCLPKEEQIGKCSTRGRKCCRRKKG<br>GSGGSGGSGGSGGSGGSMAVPETRPNHTIYINNLNSKIKKDELKKSL<br>YAIFSQFGQILDILVPRQRTPRGQAFVIFKEVSSATNALRSMQGFPFYD<br>KPMRIQYAKTDKRIPAKMKGTFVGSLQLPPLERLTLGGSGGSGGSGG<br>SGGSGGSMDLTAIYESLLSLSPDVPVPSDHGGTESSPGWGSSGPWS<br>LSPSDSSPSGVTSRLPGRSTSLVEGRSCGWVPPPPGFAPLAPRLGPE<br>LSPSPTSPTATSTTPSRYKTELCRTFSESGRCRYGAKCQFAHGLGELR<br>QANRHPKYKTELCHKFYLQGRCPYGSRCHFIHNPSEDLAAPGHPPVL<br>RQSISFSGLPSGRRTSPPPPGLAGPSLSSSSFSPSSSPPPPGDLPLSP<br>SAFSAAPGTPLARRDPTPVCCPSCRRATPISVWGPLGGLVRTPSVQS<br>LGSDPDEYASSGSSLGGSDSPVFEAGVFAPPQPVAAPRRLPIFNRISV<br>SE |
| 9 | CIRTS-NANOS3 | MGIINTLQKYYCRVRGGRCAVLSCLPKEEQIGKCSTRGRKCCRRKKG<br>GSGGSGGSGGSGGSGGSMAVPETRPNHTIYINNLNSKIKKDELKKSL<br>YAIFSQFGQILDILVPRQRTPRGQAFVIFKEVSSATNALRSMQGFPFYD<br>KPMRIQYAKTDKRIPAKMKGTFVGSLQLPPLERLTLGGSGGSGGSGG<br>SGGSGGSMGTFDLWTDYLGLAHLVRALSGKEGPETRLSPQPEPEPM<br>LEPVSALEPMPAPESVPVPGPKDQKRSLESSPAPERLCSFCKHNGES<br>RAIYQSHVLKDEAGRVLCPILRDYVCPQCGATRERAHTRRFCPLTGQ<br>GYTSVYSHTTRNSAGKKLVRPDKAKTQDTGHRRGGGGGAGFRGAGK<br>SEPSPSCSPSMST |
| 10 | CIRTS-RNaseL$^{\Delta N335}$ | MGIINTLQKYYCRVRGGRCAVLSCLPKEEQIGKCSTRGRKCCRRKKG<br>GSGGSGGSGGSGGSGGSMAVPETRPNHTIYINNLNSKIKKDELKKSL<br>YAIFSQFGQILDILVPRQRTPRGQAFVIFKEVSSATNALRSMQGFPFYD<br>KPMRIQYAKTDKRIPAKMKGTFVGSLQLPPLERLTLGGSGGSGGSGG<br>SGGSGGSWKPQSSHWGAALKDLHRIYRPMIGKLKFFIDEKYKIADTSE<br>GGIYLGFYEKQEVAVKTFCEGSPRAQREVSCLQSSRENSHLVTFYGS<br>ESHRGHLFVCVTLCEQTLEACLDVHRGEDVENEEDEFARNVLSSIFKA<br>VQELHLSCGYTHQDLQPQNILIDSKKAAHLADFDKSIKWAGDPQEVKR<br>DLEDLGRLVLYVVKKGSISFEDLKAQSNEEVVQLSPDEETKDLIHRLFH<br>PGEHVRDCLSDLLGHPFFWTWESRYRTLRNVGNESDIKTRKSESEILR<br>LLQPGPSEHSKSFDKWTTKINECVMKKMNKFYEKRGNFYQNTVGDLL<br>KFIRNLGEHIDEEKHKKMKLKIGDPSLYFQKTFPDLVIYVYTKLQNTEYR<br>KHFPQTHSPNKPQCDGAGGASGLASPGC |
| 11 | CIRTS-RNase4 | MGIINTLQKYYCRVRGGRCAVLSCLPKEEQIGKCSTRGRKCCRRKKG<br>GSGGSGGSGGSGGSGGSMAVPETRPNHTIYINNLNSKIKKDELKKSL<br>YAIFSQFGQILDILVPRQRTPRGQAFVIFKEVSSATNALRSMQGFPFYD<br>KPMRIQYAKTDKRIPAKMKGTFVGSLQLPPLERLTLGGSGGSGGSGG<br>SGGSGGSMQDGMYQRFLRQHVHPEETGGSDRYCNLMMQRRKMTL<br>YHCKRFNTFIHEDIWNIRSICSTTNIQCKNGKMNCHEGVVKVTDCRDT<br>GSSRAPNCRYRAIASTRRVVIACEGNPQVPVHFDG |
| 12 | CIRTS-RNase1 (29 - 156) | MGIINTLQKYYCRVRGGRCAVLSCLPKEEQIGKCSTRGRKCCRRKKG<br>GSGGSGGSGGSGGSGGSMAVPETRPNHTIYINNLNSKIKKDELKKSL<br>YAIFSQFGQILDILVPRQRTPRGQAFVIFKEVSSATNALRSMQGFPFYD<br>KPMRIQYAKTDKRIPAKMKGTFVGSLQLPPLERLTLGGSGGSGGSGG<br>SGGSGGSMKESRAKKFQRQHMDSDSSPSSSSTYCNQMMRRRNMT<br>QGRCKPVNTFVHEPLVDVQNVCFQEKVTCKNGQGNCYKSNSSMHIT |

| | | |
|---|---|---|
| | | DCRLTNGSRYPNCAYRTSPKERHIIVACEGSPYVPVHFDASVEDST |
| 13 | CIRTS-HRSP12 | MGIINTLQKYYCRVRGGRCAVLSCLPKEEQIGKCSTRGRKCCRRKKG<br>GSGGSGGSGGSGGSGGSMAVPETRPNHTIYINNLNSKIKKDELKKSL<br>YAIFSQFGQILDILVPRQRTPRGQAFVIFKEVSSATNALRSMQGFPFYD<br>KPMRIQYAKTDKRIPAKMKGTFVGSLQLPPLERLTLGGSGGSGGSGG<br>SGGSGGSMSSLIRRVISTAKAPGAIGPYSQAVLVDRTIYISGQIGMDPS<br>SGQLVSGGVAEEAKQALKNMGEILKAAGCDFTNVVKTTVLLADINDFN<br>TVNEIYKQYFKSNFPARAAYQVAALPKGSRIEIEAVAIQGPLTTASL |
| 14 | CIRTS-RPP25 | MGIINTLQKYYCRVRGGRCAVLSCLPKEEQIGKCSTRGRKCCRRKKG<br>GSGGSGGSGGSGGSGGSMAVPETRPNHTIYINNLNSKIKKDELKKSL<br>YAIFSQFGQILDILVPRQRTPRGQAFVIFKEVSSATNALRSMQGFPFYD<br>KPMRIQYAKTDKRIPAKMKGTFVGSLQLPPLERLTLGGSGGSGGSGG<br>SGGSGGSMENFRKVRSEEAPAGCGAEGGGPGSGPFADLAPGAVHM<br>RVKEGSKIRNLMAFATASMAQPATRAIVFSGCGRATTKTVTCAEILKRR<br>LAGLHQVTRLRYRSVREVWQSLPPGPTQGQTPGEPAASLSVLKNVPG<br>LAILLSKDALDPRQPGYQPPNPHPGPSSPPAAPASKRSLGEPAAGEG<br>SAKRSQPEPGVADEDQTA |
| 15 | CIRTS-SNRPA | MGIINTLQKYYCRVRGGRCAVLSCLPKEEQIGKCSTRGRKCCRRKKG<br>GSGGSGGSGGSGGSGGSMAVPETRPNHTIYINNLNSKIKKDELKKSL<br>YAIFSQFGQILDILVPRQRTPRGQAFVIFKEVSSATNALRSMQGFPFYD<br>KPMRIQYAKTDKRIPAKMKGTFVGSLQLPPLERLTLGGSGGSGGSGG<br>SGGSGGSMAVPETRPNHTIYINNLNEKIKKDELKKSLYAIFSQFGQILDI<br>LVSRSLKMRGQAFVIFKEVSSATNALRSMQGFPFYDKPMRIQYAKTDS<br>DIIAKMKGTFVERDRKREKRKPKSQETPATKKAVQGGGATPVVGAVQ<br>GPVPGMPPMTQAPRIMHHMPGQPPYMPPPGMIPPPGLAPGQIPPGA<br>MPPQQLMPGQMPPAQPLSENPPNHILFLTNLPEETNELMLSMLFNQF<br>PGFKEVRLVPGRHDIAFVEFDNEVQAGAARDALQGFKITQNNAMKISF<br>AKK |
| 16 | CIRTS-ZFP36$^{F126N}$ | MGIINTLQKYYCRVRGGRCAVLSCLPKEEQIGKCSTRGRKCCRRKKG<br>GSGGSGGSGGSGGSGGSMAVPETRPNHTIYINNLNSKIKKDELKKSL<br>YAIFSQFGQILDILVPRQRTPRGQAFVIFKEVSSATNALRSMQGFPFYD<br>KPMRIQYAKTDKRIPAKMKGTFVGSLQLPPLERLTLGGSGGSGGSGG<br>SGGSGGSMDLTAIYESLLSLSPDVPVPSDHGGTESSPGWGSSGPWS<br>LSPSDSSPSGVTSRLPGRSTSLVEGRSCGWVPPPPGFAPLAPRLGPE<br>LSPSPTSPTATSTTPSRYKTELCRTFSESGRCRYGAKCQNAHGLGEL<br>RQANRHPKYKTELCHKFYLQGRCPYGSRCHFIHNPSEDLAAPGHPPV<br>LRQSISFSGLPSGRRTSPPPPGLAGPSLSSSSFSPSSSPPPPGDLPLS<br>PSAFSAAPGTPLARRDPTPVCCPSCRRATPISVWGPLGGLVRTPSVQ<br>SLGSDPDEYASSGSSLGGSDSPVFEAGVFAPPQPVAAPRRLPIFNRIS<br>VSE |
| 17 | CIRTS-ZFP36$^{F126N}$<br>(NLS) | MGIINTLQKYYCRVRGGRCAVLSCLPKEEQIGKCSTRGRKCCRRKKG<br>GSGGSGGSGGSGGSGGSMAVPETRPNHTIYINNLNSKIKKDELKKSL<br>YAIFSQFGQILDILVPRQRTPRGQAFVIFKEVSSATNALRSMQGFPFYD<br>KPMRIQYAKTDKRIPAKMKGTFVGSLQLPPLERLTLGGSGGSGGSGG<br>SGGSGGSMDLTAIYESLLSLSPDVPVPSDHGGTESSPGWGSSGPWS<br>LSPSDSSPSGVTSRLPGRSTSLVEGRSCGWVPPPPGFAPLAPRLGPE<br>LSPSPTSPTATSTTPSRYKTELCRTFSESGRCRYGAKCQNAHGLGEL<br>RQANRHPKYKTELCHKFYLQGRCPYGSRCHFIHNPSEDLAAPGHPPV<br>LRQSISFSGLPSGRRTSPPPPGLAGPSLSSSSFSPSSSPPPPGDLPLS<br>PSAFSAAPGTPLARRDPTPVCCPSCRRATPISVWGPLGGLVRTPSVQ |

| | | |
|---|---|---|
| | | SLGSDPDEYASSGSSLGGSDSPVFEAGVFAPPQPVAAPRRLPIFNRISVSEKRPAATKKAGQAKKKK |
| 18 | CIRTS-CTD ($ZFP36_{176-326}$) | MGIINTLQKYYCRVRGGRCAVLSCLPKEEQIGKCSTRGRKCCRRKKGGSGGSGGSGGSGGSGGSMAVPETRPNHTIYINNLNSKIKKDELKKSLYAIFSQFGQILDILVPRQRTPRGQAFVIFKEVSSATNALRSMQGFPFYDKPMRIQYAKTDKRIPAKMKGTFVGSLQLPPLERLTLGGSGGSGGSGGSGGSGGSGHPPVLRQSISFSGLPSGRRTSPPPPGLAGPSLSSSSFSPSSSPPPPGDLPLSPSAFSAAPGTPLARRDPTPVCCPSCRRATPISVWGPLGGLVRTPSVQSLGSDPDEYASSGSSLGGSDSPVFEAGVFAPPQPVAAPRRLPIFNRISVSE |
| 19 | NTD($ZFP36_{1-100}$)-CIRTS-CTD ($ZFP36_{176-326}$) | MDLTAIYESLLSLSPDVPVPSDHGGTESSPGWGSSGPWSLSPSDSSPSGVTSRLPGRSTSLVEGRSCGWVPPPPGFAPLAPRLGPELSPSPTSPTATSTTGGSGGSGGSGGSGGSGGSMGIINTLQKYYCRVRGGRCAVLSCLPKEEQIGKCSTRGRKCCRRKKGGSGGSGGSGGSGGSGGSMAVPETRPNHTIYINNLNSKIKKDELKKSLYAIFSQFGQILDILVPRQRTPRGQAFVIFKEVSSATNALRSMQGFPFYDKPMRIQYAKTDKRIPAKMKGTFVGSLQLPPLERLTLGGSGGSGGSGGSGGSGGSGHPPVLRQSISFSGLPSGRRTSPPPPGLAGPSLSSSSFSPSSSPPPPGDLPLSPSAFSAAPGTPLARRDPTPVCCPSCRRATPISVWGPLGGLVRTPSVQSLGSDPDEYASSGSSLGGSDSPVFEAGVFAPPQPVAAPRRLPIFNRISVSE |
| 20 | Cas13d-NES | MGVKSTLVSGSKVYMTTFAEGSDARLEKIVEGDSIRSVNEGEAFSAEMADKNAGYKIGNAKFSHPKGYAVVANNPLYTGPVQQDMLGLKETLEKRYFGESADGNDNICIQVIHNILDIEKILAEYITNAAYAVNNISGLDKDIIGFGKFSTVYTYDEFKDPEHHRAAFNNNDKLINAIKAQYDEFDNFLDNPRLGYFGQAFFSKEGRNYIINYGNECYDILALLSGLRHWVVHNNEEESRISRTWLYNLDKNLDNEYISTLNYLYDRITNELTNSFSKNSAANVNYIAETLGINPAEFAEQYFRFSIMKEQKNLGFNITKLREVMLDRKDMSEIRKNHKVFDSIRTKVYTMMDFVIYRYYIEEDAKVAAANKSLPDNEKSLSEKDIFVINLRGSFNDDQKDALYYDEANRIWRKLENIMHNIKEFRGNKTREYKKKDAPRLPRILPAGRDVSAFSKLMYALTMFLDGKEINDLLTTLINKFDNIQSFLKVMPLIGVNAKFVEEYAFFKDSAKIADELRLIKSFARMGEPIADARRAMYIDAIRILGTNLSYDELKALADTFSLDENGNKLKKGKHGMRNFIINNVISNKRFHYLIRYGDPAHLHEIAKNEAVVKFVLGRIADIQKKQGQNGKNQIDRYYETCIGKDKGKSVSEKVDALTKIITGMNYDQFDKKRSVIEDTGRENAEREKFKKIISLYLTVIYHILKNIVNINARYVIGFHCVERDAQLYKEKGYDINLKKLEEKGFSSVTKLCAGIDETAPDKRKDVEKEMAERAKESIDSLESANPKLYANYIKYSDEKKAEEFTRQINREKAKTALNAYLRNTKWNVIIREDLLRIDNKTCTLFRNKAVHLEVARYVHAYINDIAEVNSYFQLYHYIMQRIIMNERYEKSSGKVSEYFDAVNDEKKYNDRLLKLLCVPFGYCIPRFKNLSIEALFDRNEAAKFDKEKKKVSGNSGSLQLPPLERLTL |
| 21 | CIRTSv2 (TBP6.7-NES-GGS) | MAVPETRPNHTIYINNLNSKIKKDELKKSLYAIFSQFGQILDILVPRQRTPRGQAFVIFKEVSSATNALRSMQGFPFYDKPMRIQYAKTDKRIPAKMKGTFVGSLQLPPLERLTLGGSGGSGGSGGSGGSGGS |
| 22 | dCas13d-NES-$ZFP36^{F126N}$ | MGVKSTLVSGSKVYMTTFAEGSDARLEKIVEGDSIRSVNEGEAFSAEMADKNAGYKIGNAKFSHPKGYAVVANNPLYTGPVQQDMLGLKETLEKRYFGESADGNDNICIQVIHNILDIEKILAEYITNAAYAVNNISGLDKDIIGFGKFSTVYTYDEFKDPEHHRAAFNNNDKLINAIKAQYDEFDNFLDNPRLGYFGQAFFSKEGRNYIINYGNECYDILALLSGLAHWVVANNEEESRISRTWLYNLDKNLDNEYISTLNYLYDRITNELTNSFSKNSAANVNYIAETLGINPAEFAEQYFRFSIMKEQKNLGFNITKLREVMLDRKDMSEIRKNHKVFD |

| | | |
|---|---|---|
| | | SIRTKVYTMMDFVIYRYYIEEDAKVAAANKSLPDNEKSLSEKDIFVINLR<br>GSFNDDQKDALYYDEANRIWRKLENIMHNIKEFRGNKTREYKKKDAPR<br>LPRILPAGRDVSAFSKLMYALTMFLDGKEINDLLTTLINKFDNIQSFLKV<br>MPLIGVNAKFVEEYAFFKDSAKIADELRLIKSFARMGEPIADARRAMYID<br>AIRILGTNLSYDELKALADTFSLDENGNKLKKGKHGMRNFIINNVISNKR<br>FHYLIRYGDPAHLHEIAKNEAVVKFVLGRIADIQKKQGQNGKNQIDRYY<br>ETCIGKDKGKSVSEKVDALTKIITGMNYDQFDKKRSVIEDTGRENAERE<br>KFKKIISLYLTVIYHILKNIVNINARYVIGFHCVERDAQLYKEKGYDINLKK<br>LEEKGFSSVTKLCAGIDETAPDKRKDVEKEMAERAKESIDSLESANPKL<br>YANYIKYSDEKKAEEFTRQINREKAKTALNAYLRNTKWNVIIREDLLRID<br>NKTCTLFANKAVALEVARYVHAYINDIAEVNSYFQLYHYIMQRIIMNERY<br>EKSSGKVSEYFDAVNDEKKYNDRLLKLLCVPFGYCIPRFKNLSIEALFD<br>RNEAAKFDKEKKKVSGNSGSLQLPPLERLTLGGSGGSGGSGGSGGS<br>GGSMDLTAIYESLLSLSPDVPVPSDHGGTESSPGWGSSGPWSLSPSD<br>SSPSGVTSRLPGRSTSLVEGRSCGWVPPPPGFAPLAPRLGPELSPSP<br>TSPTATSTTPSRYKTELCRTFSESGRCRYGAKCQNAHGLGELRQANR<br>HPKYKTELCHKFYLQGRCPYGSRCHFIHNPSEDLAAPGHPPVLRQSIS<br>FSGLPSGRRTSPPPPGLAGPSLSSSSFSPSSSPPPPGDLPLSPSAFSA<br>APGTPLARRDPTPVCCPSCRRATPISVWGPLGGLVRTPSVQSLGSDP<br>DEYASSGSSLGGSDSPVFEAGVFAPPQPVAAPRRLPIFNRISVSE |
| 23 | CIRTSv2-GFP | MAVPETRPNHTIYINNLNSKIKKDELKKSLYAIFSQFGQILDILVPRQRTP<br>RGQAFVIFKEVSSATNALRSMQGFPFYDKPMRIQYAKTDKRIPAKMKG<br>TFVGSLQLPPLERLTLGGSGGSGGSGGSGGSGGSVSKGEELFTGVV<br>PILVELDGDVNGHKFSVSGEGEGDATYGKLTLKFICTTGKLPVPWPTL<br>VTTLTYGVQCFSRYPDHMKQHDFFKSAMPEGYVQERTIFFKDDGNYK<br>TRAEVKFEGDTLVNRIELKGIDFKEDGNILGHKLEYNYNSHNVYIMADK<br>QKNGIKVNFKIRHNIEDGSVQLADHYQQNTPIGDGPVLLPDNHYLSTQ<br>SALSKDPNEKRDHMVLLEFVTAAGITLGMDELYK |
| 24 | CIRTSv2-ZFP36$^{F126N}$ | MAVPETRPNHTIYINNLNSKIKKDELKKSLYAIFSQFGQILDILVPRQRTP<br>RGQAFVIFKEVSSATNALRSMQGFPFYDKPMRIQYAKTDKRIPAKMKG<br>TFVGSLQLPPLERLTLGGSGGSGGSGGSGGSGGSMAVPETRPNHTIY<br>INNLNSKIKKDELKKSLYAIFSQFGQILDILVPRQRTPRGQAFVIFKEVSS<br>ATNALRSMQGFPFYDKPMRIQYAKTDKRIPAKMKGTFVGSLQLPPLER<br>LTLGGSGGSGGSGGSGGSGGSMDLTAIYESLLSLSPDVPVPSDHGGT<br>ESSPGWGSSGPWSLSPSDSSPSGVTSRLPGRSTSLVEGRSCGWVPP<br>PPGFAPLAPRLGPELSPSPTSPTATSTTPSRYKTELCRTFSESGRCRY<br>GAKCQNAHGLGELRQANRHPKYKTELCHKFYLQGRCPYGSRCHFIHN<br>PSEDLAAPGHPPVLRQSISFSGLPSGRRTSPPPPGLAGPSLSSSSFSP<br>SSSPPPPGDLPLSPSAFSAAPGTPLARRDPTPVCCPSCRRATPISVW<br>GPLGGLVRTPSVQSLGSDPDEYASSGSSLGGSDSPVFEAGVFAPPQP<br>VAAPRRLPIFNRISVSE |

**Supplementary Table 4**: qPCR primer sequences

| # | Target | Sequence (5’ to 3’): |
|---|---|---|
| 1 | PMP22-fwd | TGGAAGCTGCAGGCTTAGTC |
| 2 | PMP22-rev | ACAGCGTAACCCCTTCTTCC |
| 3 | SNCA-fwd | CAACAGTGGCTGAGAAGACCA |

| | | |
|---|---|---|
| 4 | SNCA-rev | GCTCCTTCTTCATTCTTGCCCA |
| 5 | GAPDH-fwd | GTCTCCTCTGACTTCAACAGCG |
| 6 | GAPDH-rev | ACCACCCTGTTGCTGTAGCCAA |
| 7 | NFKB1-fwd | GCAGCACTACTTCTTGACCACC |
| 8 | NFKB1-rev | TCTGCTCCTGAGCATTGACGTC |
| 9 | B4GALNT1-fwd | TGAGGCTGCTTTCACTATCCGC |
| 10 | B4GALNT1-rev | GAGGAAGGTCTTGGTGGCAATC |
| 11 | CCND1-fwd | AGAAGCTGTGCATCTACACCGACA |
| 12 | CCND1-rev | TGATCTGTTTGTTCTCCTCCGCCT |
| 13 | UCA1-fwd | CTTCTGCATAGGATCTGCAATCAG |
| 14 | UCA1-rev | TTTTGTCCCCATTTTCCATCATACG |
